# Propofol anesthesia reduces cortical communication complexity

**DOI:** 10.64898/2026.11.30.770399

**Authors:** Danai G. Sakelliadou, Alexandra G. Bardon, Scott L. Brincat, Jacob A. Donoghue, Emery N. Brown, Earl K. Miller

## Abstract

A prominent theory of how general anesthesia induces unconsciousness proposes that it disrupts normal cortical communication. However, most of the evidence thus far has come from studies of brain rhythm synchronization and comparisons of feedforward sensory signals at different levels of the cortical hierarchy. We directly quantified interareal communication between neuronal populations before, during, and after recovery from propofol anesthesia in non-human primates (NHPs). We found that anesthesia actually increased the strength of interareal communication, but dramatically reduced the complexity of the neural patterns mediating it. In the awake state, communication between each pair of areas was conveyed through multiple dimensions (distinct activity patterns), and each area multiplexed partially distinct activity patterns to interact with different communication partners. Under anesthesia, communication collapsed down toward a single dimension that was instead broadcast across all cortical areas. The remaining communication under anesthesia used largely distinct neural patterns from the awake state and, unlike the awake state, was strongly modulated by low-frequency delta rhythms: It was strongest when delta phase was aligned between a pair of areas. These results directly demonstrate the changes in neural population communication induced by anesthesia, and relate them to previous work at the level of brain rhythms.

## Introduction

The molecular targets^1^ of most anesthetics are well known, but how they induce unconsciousness is still unclear. We are still developing an understanding of how anesthesia disrupts network-level dynamics^2^.

A consistent pattern of changes in brain rhythms, measured externally as the EEG or within the brain as local field potentials (LFPs), has been observed across several different anesthetic agents. Loss of consciousness is typically marked by a broad decline in high-frequency cortical activity, accompanied by a strong increase in low-frequency (∼1–4 Hz) delta rhythms^3–8^. These low-frequency rhythms show interareal phase offsets under anesthesia that are dramatically altered from the awake state^3,5^.

These results have contributed to a popular hypothesis that anesthesia-induced unconsciousness might be related to a disruption of normal cortical communication^3–5^. A limitation of the existing evidence for this hypothesis is that it is based primarily on altered long-range functional connectivity of neural mass measures (e.g. LFP/EEG synchrony, hemodynamic signal correlation)^3–11^ and weak propagation of sensory signals to higher levels in the cortical hierarchy^12–14^. We aimed to provide direct evidence of how anesthesia affects communication between neuronal populations.

Recent work has developed analytical tools that leverage large-scale sampling of neuronal populations to measure interareal communication in the awake brain. They are based on multivariate regression methods, in which patterns of activity across a “target” neural population are predicted by activity across a “source” population, mapped through a set of fitted weights^15^. A key finding is that cortical interareal communication is typically mediated by a “communication subspace”, a small number of latent dimensions of functional connectivity^16–19^ (Fig. 1A).

**Figure 1.**
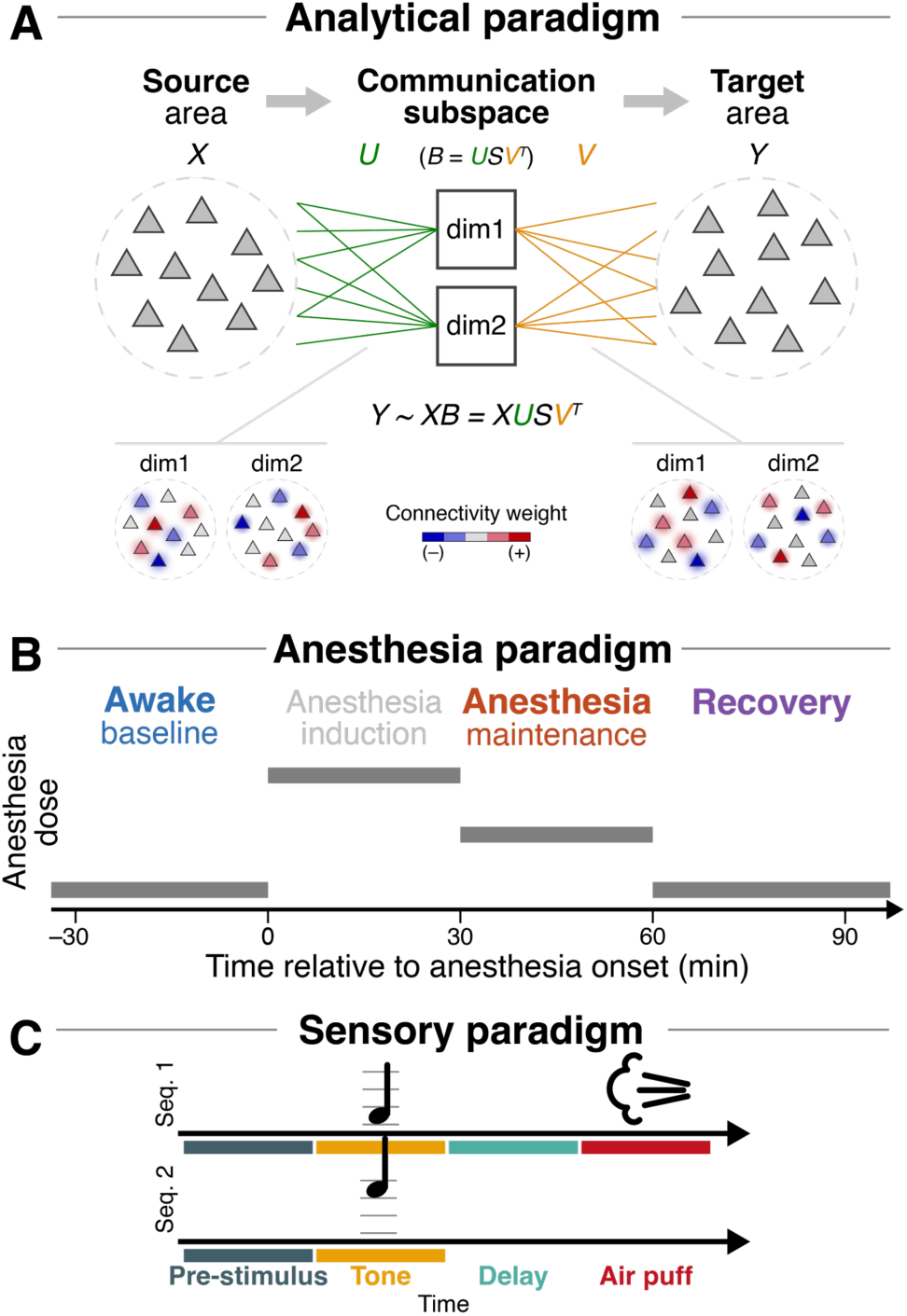
Experimental and analytical paradigms. (**A**) Reduced-rank regression analysis to estimate “communication subspaces”. Population activity in a target area (*Y*) is explained by population activity in a source area (*X*) combined with a set of fitted weights (*B*). The weights can be reduced to a low-rank combination of a few dimensions reflecting efferent driving patterns in the source (*U*, left) and afferent patterns driven in the target (*V*, right), scaled by their magnitudes (singular values, *S*). (**B**) Neural activity was sampled continuously before, during, and following recovery from propofol anesthesia. Our results focus on the pre-anesthesia awake baseline (blue), maintained anesthesia (red), and post-anesthesia recovery (purple) states. (**C**) Auditory (tone) and tactile (air puff to face) stimuli were delivered passively throughout all states, in two distinct stimulus sequences (rows). Colored bars beneath each sequence reflect the set of four within-trial time epochs used for analyses. We focus primarily on the “Pre-stimulus” epoch just prior to each stimulus sequence, which was constant across sequences. Similar results for the other epochs are presented in the Supplement.

Intuitively, this means that communication is best characterized by a small set of activity patterns across a source population (Fig. 1A, lower-left) that are uniquely effective in driving a small set of activity patterns across a target population (Fig. 1A, lower-right). These communication subspaces have been suggested as a general mechanism for selective, flexible cortical communication. They embody a lock-and-key-like mechanism, in which only specific patterns of neural population activity in an area are routed to any given target area, while others are reserved for distinct targets or for private internal computations^17,20^.

We used these reduced-rank regression (RRR) tools to characterize how interareal cortical communication is altered during anesthesia-induced unconsciousness. We tracked neural population spiking activity and LFPs in four cortical areas from a pre-anesthesia awake state through deep propofol-induced anesthesia and recovery. We found that, unexpectedly, anesthesia did not simply decrease the strength of interareal communication. Instead, anesthesia increased communication strength, but dramatically reduced the dimensionality of the neural patterns mediating communication. In the awake state, communication between each pair of areas was routed through multiple dimensions (distinct activity patterns). Each area also multiplexed distinct activity patterns to interact with different communication partners. Under anesthesia, communication collapsed down toward a single dimension that was instead broadcast across all cortical areas, unlike the distinct patterns seen in the awake state. The communication dimension remaining under anesthesia reflected population patterns reoriented away from those used for normal communication and its strength was modulated by the relative phase of delta rhythms between source and target areas. These results provide key evidence for the communication-disruption hypothesis of anesthesia at the level of neural population spiking activity and demonstrate how anesthesia dramatically reduces the complexity of cortical communication.

## Results

We examined interareal cortical communication under propofol anesthesia-induced unconsciousness in two non-human primates (NHPs; macaque monkeys). In each experimental session, we used planar “Utah” arrays to track neural population activity in four cortical areas (ventrolateral prefrontal cortex [vlPFC], frontal eye fields [FEF], posterior parietal cortex [PPC], and auditory cortex in the superior temporal gyrus [STG]) across a pre-anesthesia awake state, during maintained deep propofol anesthesia, and through post-anesthesia recovery (Fig. 1B). Throughout this sequence of awake and anesthetized states, we regularly delivered sparse passive sensory stimulation (auditory tones and tactile air puffs to the face; Fig. 1C). We treated trials of this passive sensory paradigm as independent observations in our analyses. Throughout the main text, we report results computed from the “pre-stimulus” inter-trial epochs just prior to each set of presented stimuli (Fig. 1C), and pooled (averaged) across all directed pairs of sampled areas. For the main findings, similar results are presented for the peri-stimulus epochs (in the Supplement, as noted below) and for each individual area pair. We report data from a total of *n* = 21 anesthesia sessions (subject M: 10, subject J: 11).

### Interareal communication dimensionality collapsed to a single dimension under anesthesia

We used reduced-rank regression (RRR)^21,15^ to quantify communication between cortical areas^17–19,22^. This optimally expresses spike rate activity in a “target” neural population in terms of combinations of latent patterns of activity across a “source” population (Fig. 1A). This can be thought of as a “communication subspace”, a subset of the space of all possible source activity patterns that effectively drives activity in the target. A key parameter here is the communication dimensionality: how many independent patterns in a source area are required to reliably predict activity in a target area. We estimated communication dimensionality with *q\**, the smallest number of source patterns whose cross-validated performance in predicting target activity is within one standard error of its maximum (Fig. 2A).

**Figure 2.**
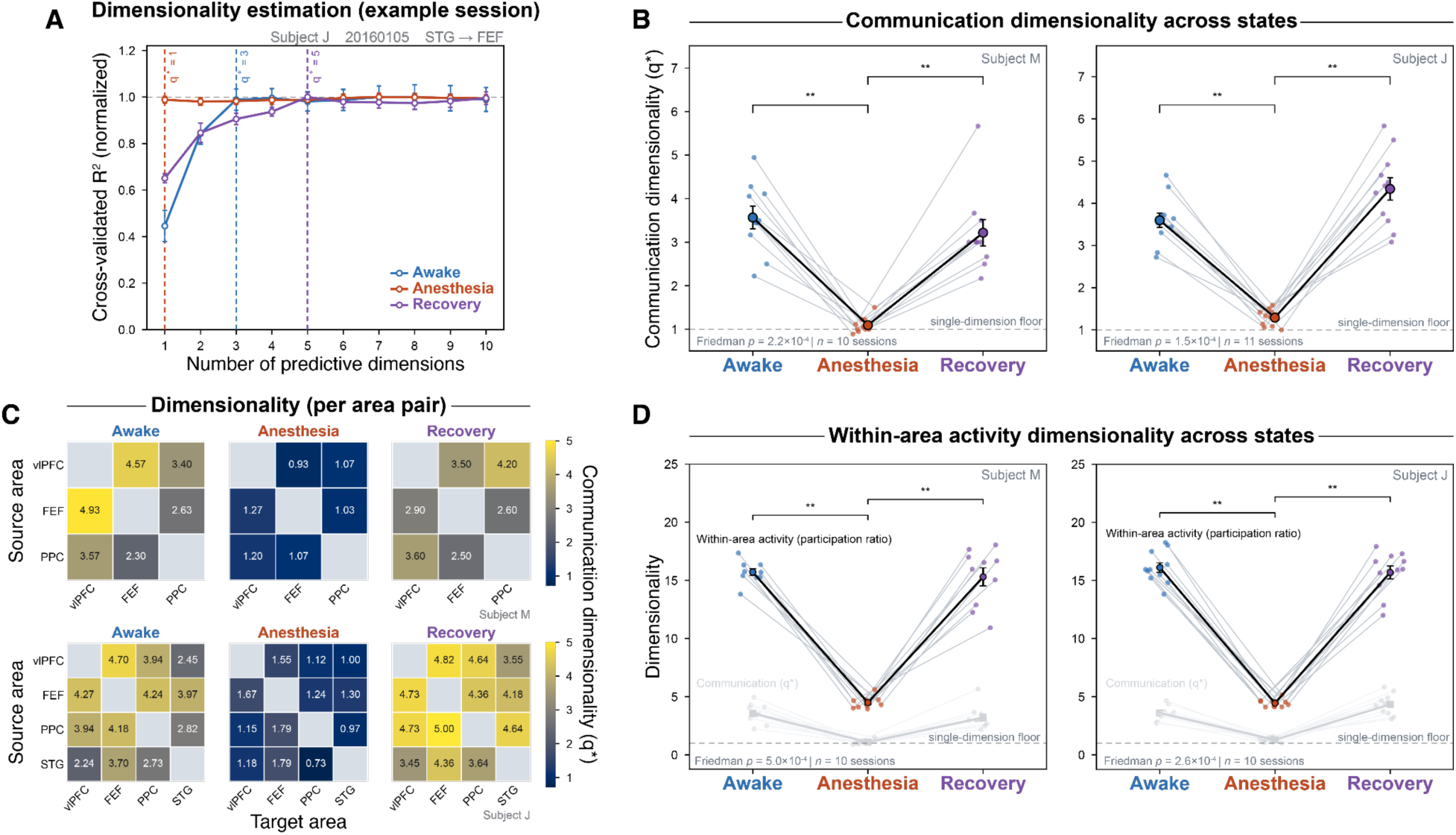
Interareal communication dimensionality collapsed to a single dimension during anesthesia. (**A**) Across-session mean ± SEM of cross-validated predictive performance (*R²*) of reduced-rank regression models as a function of rank (number of dimensions), within pre-anesthesia awake state (blue), during propofol anesthesia (red), and post-anesthesia recovery (purple). Values are normalized to their asymptotic value within each state. Estimated optimal rank (communication dimensionality *q\**) for each state is annotated with a dashed line. (**B**) Estimated communication dimensionality (*q\**) during awake, anesthesia, and recovery states. Each small dot represents mean values across all directed area pairs for a single session, with individual sessions connected across states by gray lines. Larger symbols reflect across-session mean ± SEM. Asterisks mark significant pairwise differences between states (Wilcoxon test, FDR-corrected); significance of overall omnibus difference shown at bottom (Friedman omnibus test). Communication dimensionality collapses under anesthesia and reverses on recovery. (**C**) Estimated communication dimensionality (*q\**) between all pairs of source (heatmap rows) and target (heatmap columns) areas, during awake (left), anesthesia (middle), and recovery (right) states. Note that few neurons were recorded in area STG in subject M, and it was thus omitted. Despite some variance in awake dimensionality, all area pairs show a robust dimensional collapse under anesthesia. (**D**) Within-area population activity dimensionality shows more moderate collapse under anesthesia. Estimated within-area activity dimensionality (small dots: single sessions, large dots: means across all sessions) within awake, anesthetized, and recovery states. Anesthesia also reduced the within-area activity dimensionality, but it remained well above the communication dimensionality (gray): ∼4 dimensions, rather than ∼1.

Within the pre-anesthesia awake state, each pair of cortical areas used multiple dimensions to communicate. Pooled across all directed pairs of areas, the mean *q\** was 3.57 (subject M) and 3.60 (subject J; Fig. 2B, blue symbols). The exact estimated communication dimensionality varied somewhat across area pairs (from *q\** ∼2–5; Fig. 2C, left), but was significantly greater than 1 for 17 of 18 directed area pairs (*p* ≤ 0.028, one-sided Wilcoxon signed-rank test). This suggests that cortical areas typically communicate using a small set of multiple distinct population activity patterns, as has been found previously for communication between various cortical areas^17–19,22^.

During propofol anesthesia, communication collapsed down to a single dimension. The mean *q\** pooled across area pairs was 1.09 (subject M) and 1.29 (subject J; Fig. 2B, red). Communication dimensionality differed across the three states in both subjects (subject M: *p* = 2.2 x 10^-4^; subject J: *p* = 1.5 x 10^-4^, Friedman omnibus test) and the reduction from the pre-anesthesia awake state to anesthesia was significant (subject M: *p* ≤ 0.002; subject J: *p* ≤ 0.001, paired two-sided Wilcoxon signed-rank test). This reduction was largely consistent across sampled cortical area pairs (Fig. 2C, center) and across time epochs with sensory stimulation vs. no stimulation (Fig. S1). Following recovery from anesthesia, interareal communication returned to a dimensionality (3.22 for subject M, 4.34 for subject J) similar to the pre-anesthesia state (subject M: *p* = 0.168; subject J: *p* = 0.067). This indicates the dimensionality reduction was not related to any general state change or drift over time, but specifically and reversibly related to the subjects’ state of anesthesia. We also confirmed these results in an independent dataset recorded from a separate NHP subject (subject L) under propofol anesthesia, which featured a distinct auditory “oddball” stimulation paradigm and laminar neural recordings (Fig. S2; see Methods for details). These results suggest propofol anesthesia induces a stark, but reversible, reduction of the dimensionality of interareal communication.

This dimensionality reduction was not simply due to the well-known overall decrease in spiking under propofol anesthesia.^4^ We controlled for this by randomly deleting spikes from each neuron in the awake and recovery data until that neuron’s firing rate matched its rate under anesthesia and re-estimating communication dimensionality on the rate-matched data. Both the dimensionality decrease from awake to anesthesia and the dimensionality increase from anesthesia to recovery remained significant when spike rates were matched between them (Fig. S3).

This dimensionality reduction was also not simply due to unreliable, noisy signals resulting in poor fits by our reduced-rank regression models. We computed the cross-validated variance explained (multivariate *R²*) by each fitted model at the estimated optimal dimensionality for each area pair, session, and state. We compared the observed *R²* values to the null distribution expected by chance, estimated by shuffling or circularly shifting trials to break the source/target trial correspondence while maintaining the individual statistics of the source and target (see Methods). Observed *R²* values, pooled across area pairs, exceeded the null distributions estimated by both methods (*p* < 0.05, one-sided randomization test). Critically, reliability did not decline under anesthesia: *R²* was not lower in anesthesia but instead ∼6-fold higher (geometric mean of per-session ratios: 6.5 in subject M, 5.8 in subject J; awake vs. anesthesia: *p* ≤ 0.002 for subject M, *p* ≤ 0.001 for subject J, paired Wilcoxon test). This confirms that the collapse of interareal communication dimensionality under anesthesia is not due to communication ceasing or becoming less reliable.

The anesthesia-induced collapse toward a single dimension could, in theory, be a consequence of each area’s population activity itself collapsing down to only a single dimension. An area cannot have independent communication dimensions if its activity is itself only one-dimensional. Thus, we wanted to measure whether communication was limited by the capacity of each area’s own activity. Here we show that was not the case. We quantified the effective dimensionality of each area’s population activity as the participation ratio of its covariance matrix (see Methods). Note that this reflects the dimensionality of the raw spiking activity; this is distinct from the “coding dimensionality”^23^, which only reflects differences between task conditions. On average, population activity within each area spanned ∼16 independent dimensions during the awake state (Fig. 2D, darker lines; subject M: 15.7, subject J: 16.1). Although within-area activity dimensionality decreased under anesthesia (subject M: *p* ≤ 0.002, subject J: *p* ≤ 0.001), it remained ∼4 dimensions, well above a single across-area communication dimension (Fig. 2D; subject M: 4.5, subject J: 4.5).

### Communication concentrated rather than weakened under anesthesia

The collapse of interareal communication to a single dimension in anesthesia might be expected to reflect a reduction in the overall strength of communication. We show instead that the overall strength of interareal communication not only does not weaken under anesthesia, but it actually increases. We quantified overall interareal communication strength as the “communication fraction”^15^, the share of the target population’s covariance carried by the communicated signal from the source (projection of cross-validated source activity onto the estimated full-rank communication subspace). As dimensionality collapses under anesthesia, the communication fraction does the opposite: It rises roughly 8-fold (Fig. 3A; subject M: geometric mean of per-session ratios = 9.2x, *p* ≤ 0.002; subject J: 7.5x, *p* ≤ 0.001; two-sided Wilcoxon signed-rank test). During recovery from anesthesia, this reversed and the communication fraction returned to values similar to the pre-anesthesia awake state (Fig. 3A; subject M: *p* = 0.63; subject J: *p* = 0.52). This indicates that under anesthesia interareal communication strength does not decrease, but actually reversibly increases.

**Figure 3.**
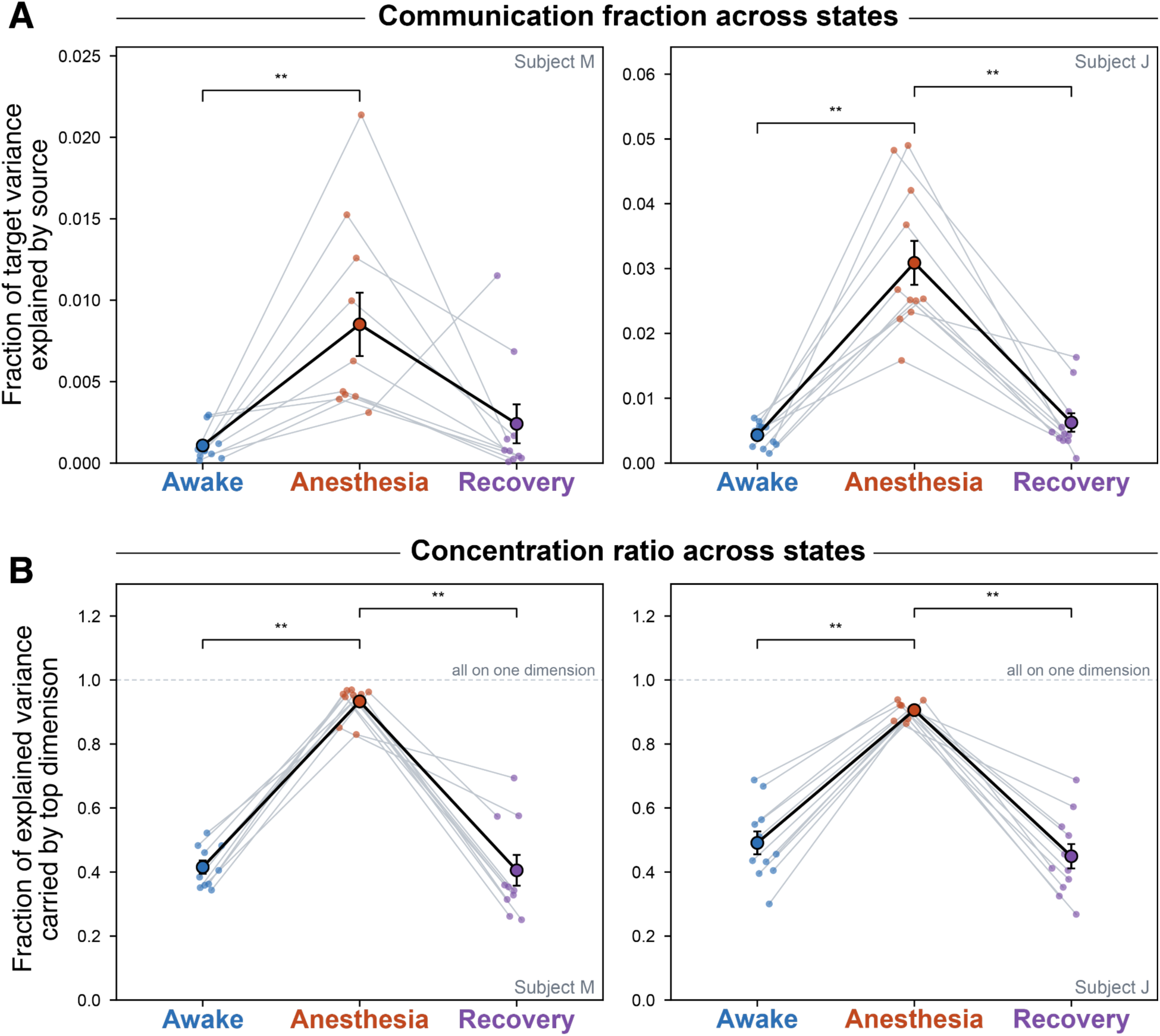
Under anesthesia, interareal communication strength increased and concentrated into a single dimension. (**A**) Across-session mean ± SEM of communication fraction (share of target population’s covariance carried by the communicated signal from the source, mapped through the estimated full-rank communication subspace) in pre-anesthesia awake state, during anesthesia, and during recovery (dots: single sessions). This measure of interareal communication strength increased roughly eightfold under anesthesia, and returned to pre-anesthetic levels on recovery. (**B**) Across-session mean ± SEM of concentration ratio (ratio of communicated variance within top dimension to total full-rank communicated variance). Concentration ratio increased from ∼50% awake to ∼90% under anesthesia, indicating a concentration of interareal communication within a single dominant mode.

These results, taken with those in the previous section, suggest that interareal communication concentrates into a single dimension under anesthesia. We tested this explicitly using a “concentration ratio” statistic, the ratio of the communicated variance within the single top communication dimension (rank-1) to the total communicated variance across all dimensions (full-rank). This quantifies how concentrated communication is within the single top communication subspace dimension. Awake, the top dimension carried roughly half of the total communicated variance (Fig. 3B; subject M: 0.42, subject J: 0.49). Under anesthesia, this fraction increased such that almost all the communicated variance was routed through the single top dimension (Fig. 3B; subject M: 0.93, *p* ≤ 0.002, subject J: 0.91, *p* ≤ 0.001). This again returned to normal awake levels on recovery (Fig. 3B). These results show that anesthesia does not weaken interareal communication, but rather concentrates it into a single dominant mode.

### Anesthesia shifted communication toward a single shared broadcast signal

In the awake state, each pair of areas communicated via multiple independent dimensions. Under anesthesia, we have shown this collapsed down to a single dimension of communication between each area pair. This raises the question of whether the remaining single dimensions are distinct for each pair of areas, so each area multiplexes different patterns to communicate with different communication partners. Alternatively, anesthesia could effectively reduce communication to one single channel broadcasting the same signal across the cortex. We found evidence for the latter.

Following MacDowell et al. (2025)^19^, we quantified the degree to which cortical communication was multiplexed by measuring the effective dimensionality of an area’s entire set of communication axes with all of its communication partners. The mapping weight matrix fitted to each directed area pair (*B* in Fig. 1A) was decomposed via singular value decomposition (SVD) into components reflecting the efferent mapping from the source area (*U* in Fig. 1A) and the afferent mapping into the target area (*V* in Fig. 1A). For each source area, we concatenated its top (rank-1) communication axis to each of its targets into a matrix and estimated the effective dimensionality (participation ratio) of that set of axes (see Methods). We refer to this as the “efferent multiplexing index”. The analogous “afferent multiplexing index” performs the same computations on the set of axes a given target area receives from all of its sources. Both the efferent and afferent multiplexing indices range from 1 to one less than the number of areas sampled. A high value means the area routes communication to/from its partners through distinct, independent dimensions. That is, its activity multiplexes multiple communication dimensions to different targets, or from different sources. A low value (∼1) means a single shared dimension carries all communication out of/into the area. That is, it broadcasts a common signal to, or receives a common signal from, all of its communication partners. Note that, because this analysis only used the top communication dimension for each area pair, it likely conservatively underestimates the number of independent dimensions in the awake state.

In the awake state, we found evidence for moderate multiplexing of communication dimensions. On average, each cortical area contained about two independent dimensions for communicating to its targets (efferent multiplexing index: 1.58 for subject M, 1.87 for subject J) and receiving communication from its sources (afferent multiplexing index: 1.55 for subject M, 1.74 for subject J; Fig. 4A). These results suggest that the conscious cortex typically partially multiplexes different channels for interareal communication to/from different communication partners, consistent with previous work^19^.

**Figure 4.**
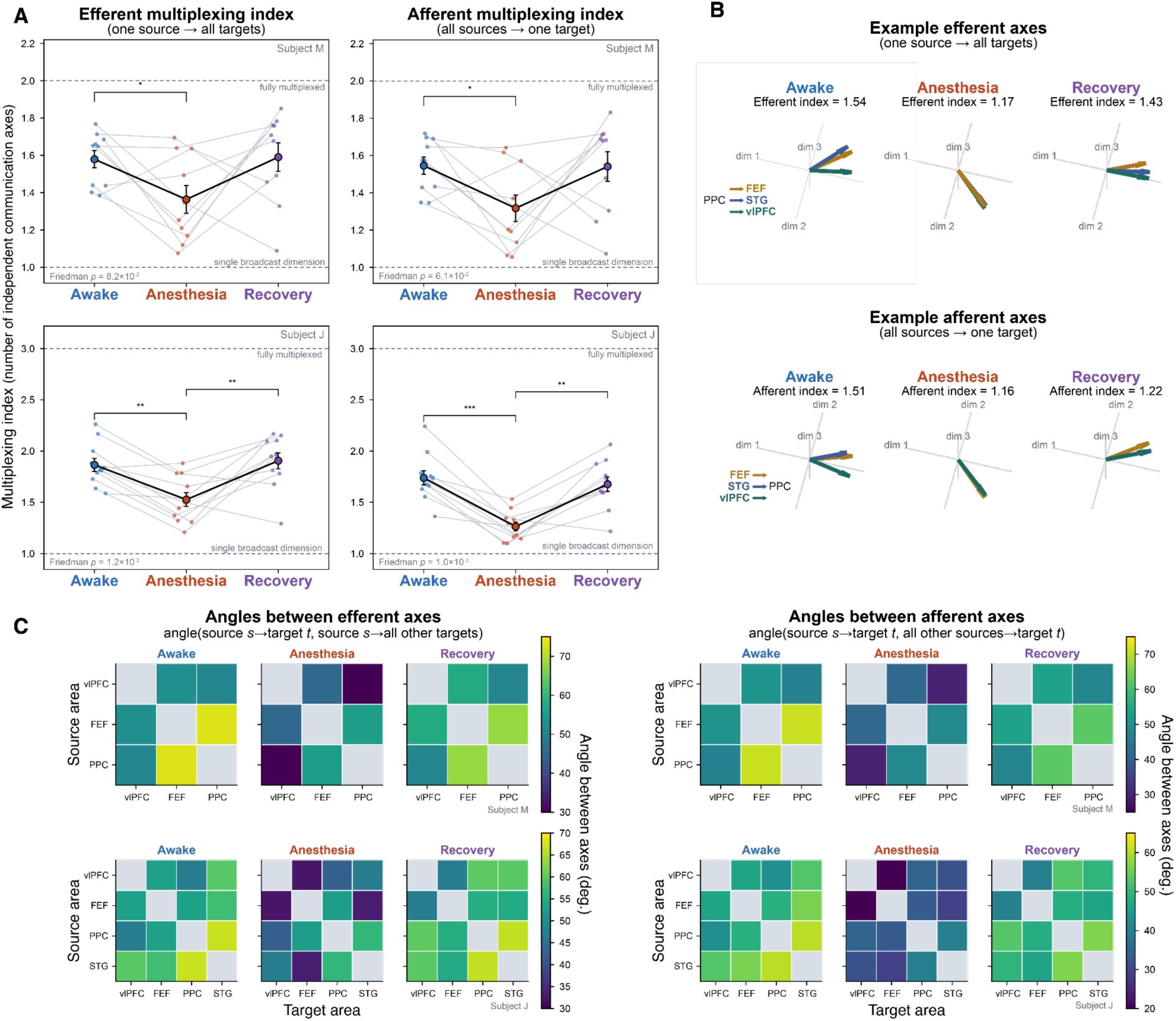
Anesthesia collapsed interareal multiplexing onto a shared broadcast signal. (**A**) Across-session mean ± SEM multiplexing index (number of independent communication dimensions an area maintains with its communication partners) across awake, anesthesia, and recovery states, for both sides of communication channels: efferent connections from a source to all its targets (left) and afferent connections from all sources to a target (right). Dashed lines show the minimum (1) and maximum (the number of partners) possible values of the index. Under anesthesia, communication reversibly collapses toward a single shared broadcast dimension, for both efferent and afferent connections. (**B**) Top efferent communication axes for a single example area (PPC, subject J) and session to all its targets (top row) and top afferent axes into the same area from all its sources (bottom row). Axes are plotted as vectors in a 3D communication subspace. Axes are spread apart during the awake state, indicating moderate independence, but collapse onto one direction in anesthesia. (**C**) Mean angle between pairs of an area’s communication routes. Both heatmap axes are the area’s communication partners: the value in row i and column j is the angle between the rank-1 axis carrying communication to (left plots) or from (right plots) partner i and the axis to or from partner j, averaged over sessions and over every area having both i and j as partners. All values decrease from awake to anesthesia, indicating communication axes to different targets/from different sources become more aligned.

Under anesthesia, these values dropped toward 1, indicating a collapse toward a single common broadcast dimension. The effective number of independent communication routes decreased from the awake state to anesthesia, similarly for both the source and target sides of communication channels (Fig. 4A). On the source side, the effective number of distinct efferent communication dimensions decreased from 1.58 to 1.36 in subject M (*p* = 0.049) and from 1.87 to 1.53 for subject J (*p* = 0.002). On the target side, the number of distinct afferent dimensions reduced from 1.55 to 1.32 for subject M (*p* = 0.020) and 1.74 to 1.26 for subject J (*p* ≤ 0.001). This reduction reversed on recovery from anesthesia. The effective number of communication routes returned to values statistically indistinguishable from the awake state (awake vs recovery: efferent *p* = 0.43 and 0.77, afferent *p* = 0.63 and 0.58, for subjects M and J). These results indicate that anesthesia not only reduces the dimensionality of cortical communication, but also causes communication dimensions between different area pairs to become more similar.

The fact that within-area activity dimensionality remains ∼4–5 dimensions under anesthesia (Fig. 2D) suggests that it also cannot explain the collapse toward a single broadcast dimension. To further rule out an explanation based on a reduction of within-area activity dimensionality, for each area and anesthesia state we used a Monte Carlo method to generate random synthetic subspaces matched to the real covariance structure (and thus within-area dimensionality) of each individual area, but with only chance levels of interareal communication^24^. If the observed reduction of multiplexing was due solely to a concentration of within-area activity into a lower-dimensional space, multiplexing index values computed on this covariance-matched synthetic data should be similar to the values computed on the real observed data. Instead, the indices computed on the real observed data were significantly lower than those computed on the synthetic data (*p* ≤ 0.002 in subject M and *p* ≤ 0.001 in subject J, in all three states). This indicates that anesthesia drives cortical communication to converge onto shared axes over and above the mere passive consequence of reduced within-area activity dimensionality.

Geometrically, the collapse toward a single broadcast dimension corresponds to a narrowing of the angle between an area’s communication axes to/from its communication partners. This can be seen directly in the efferent and afferent connections of single-session data from an example area (PPC; Fig. 4B). Its axes to (Fig. 4B, top) and from (Fig. 4B, bottom) all its connection partners were spread apart while awake (Fig. 4B, left). Under anesthesia, they collapsed down to approximately a single shared direction (Fig. 4B, center). Pooled over areas, axis-pairs, sessions, and over afferent and efferent directions, the mean (± SEM) angle between axes for distinct targets/sources fell from 57.4° ± 2.9° to 41.7° ± 5.0° in subject M and from 53.6° ± 2.0° to 37.4° ± 2.4° in subject J (Fig. S4). This corresponds to an increase in the median angle cosine from 0.53 to 0.747 in subject M (*p* = 0.027) and from 0.63 to 0.84 in subject J (*p* ≤ 0.001). This narrowing reversed on recovery, with angles returning to being statistically indistinguishable from the pre-anesthesia awake state in both subjects (Fig. S4). Broadly consistent effects were observed within all the efferent connections out of, and all afferent connections into, each individual area (Fig. 4C).

### The communication dimensions remaining under anesthesia reoriented relative to the awake state

Our results show that anesthesia reduced the multiple dimensions of communication between each pair of cortical areas to effectively a single dimension. This raised the question of whether anesthesia simply pared away weaker channels of communication, leaving the single leading dimension for each area pair intact, or whether communication was routed through a distinct channel under anesthesia. We found evidence for the latter.

To quantify the similarity between communication dimensions before and during anesthesia, we first fit rank-1 regression models separately to activity in each state, and measured the angle between the fitted awake and anesthesia axes, separately for their source and target sides.

We found that under anesthesia, the estimated communication axis rotated out of alignment with the awake state. The angles between communication axes estimated under awake and anesthetized states differed by ∼65–75° (Fig. 5A, red arrows). To estimate the distribution of rotations expected by chance, under the null hypothesis of identical communication axes between states, we randomly permuted the state labels of trials within each session (Fig. 5A, purple lines/fills). The observed rotations were all greater than expected by chance, for both the source axes (subject M: 74.6 ± 1.1°, *p* ≤ 0.002; subject J: 70.7 ± 0.9°, *p* ≤ 0.001) and the target axes (subject M: 73.1 ± 1.2°, *p* ≤ 0.002; subject J: 64.2 ± 1.5°, *p* ≤ 0.001). To estimate the maximum expected rotation, given the dimensionality of the subspaces relative to the full population, we used a Monte Carlo method to generate random pairs of subspaces sampled from the covariance structure of the awake and anesthetized state data (Fig. 5A, gray lines/fills; see Methods for details). The observed rotations were also significantly less than these expected maximum values, for both the source axes (subject M: *p* ≤ 0.002, subject J: *p* ≤ 0.001) and target axes (subject M: *p* ≤ 0.002; subject J: *p* ≤ 0.001). These results indicate that interareal communication under anesthesia relied on distinct, but not fully orthogonal, patterns of neural activity compared to the awake state.

**Figure 5.**
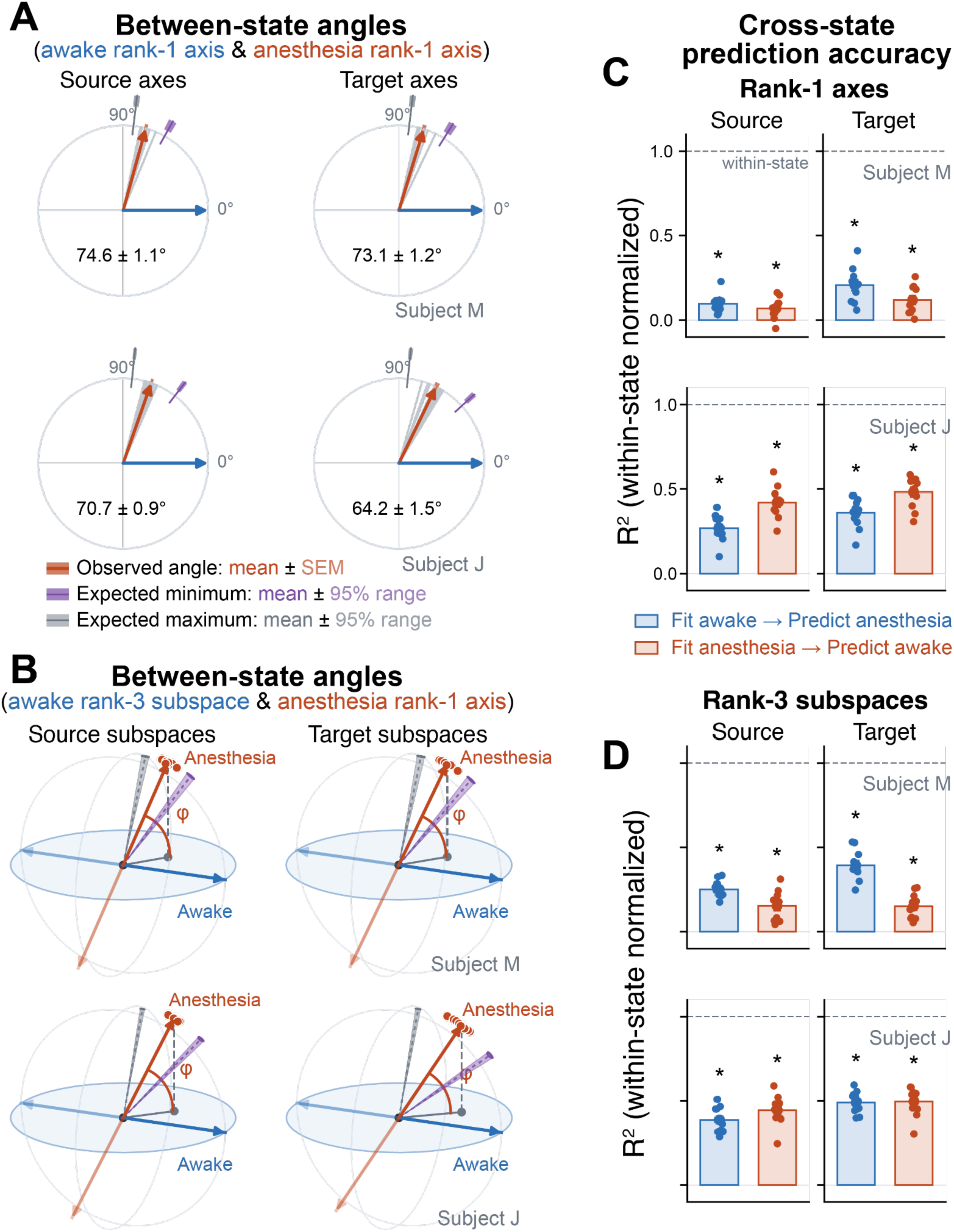
The remaining communication subspace under anesthesia reoriented relative to the awake state. (**A**) Angles between rank-1 communication axes estimated from awake (blue arrow, equal to 0 by definition) and anesthetized states (red arrow: mean across area pairs and sessions; gray lines: individual sessions). A value of 0 would indicate the axes are identical between states; a value of 90° would indicate they are perfectly orthogonal. For comparison, estimates (±95% range) are shown of the minimum (purple) and maximum (gray) expected angles, given the statistics of the data within each state (see Methods for details). Results are shown for both the source (left) and target (right) axes. (**B**) Angles between the rank-1 communication axes under anesthesia and the optimal rank-3 communication subspaces (φ) in the awake condition (depicted here as a 2D plane; red arrow: across-session mean; red dots: individual sessions). Purple and gray fills show estimates of the minimum and maximum expected angles, respectively, given the per-state data. Results are shown for both the source (left) and target (right) axes. (**C**,**D**) Prediction accuracy (*R*^2^) for communication subspaces fitted to one state, then predicting data from a different state (blue: fit to awake, tested on anesthesia; red: fit to anesthesia, tested on awake; dots: individual sessions). Values are normalized to the accuracy obtained from fitting and cross-validated prediction on the same state. Thus, a value of 1 would indicate perfect transfer between states, while 0 would indicate no cross-state transfer. Results are shown for rank-1 (**C**) and rank-3 (**D**) subspace fits, and for both the source (left) and target (right) subspaces. Together, all these results show that the subspace used for interareal communication under anesthesia is substantially, but not fully, reoriented away from that used in the awake state.

While these results indicate that the dominant cortical communication axes were not preserved under anesthesia, it remained possible that communication under anesthesia preserved a lower-order awake dimension, or some linear combination of awake dimensions. To examine this possibility, we measured the angle between the rank-1 communication axis estimated under anesthesia and the span of the rank-3 communication subspace estimated during the awake state. These ranks were chosen to match the previously estimated optimal communication dimensionality during each state (Fig. 2). The resulting angles ranged from ∼55°–63° (Fig 5B, red arrows). As with the rank-1 angles above, these rotations were significantly greater than chance, for both the source axes (subject M: *p* ≤ 0.002, subject J: *p* ≤ 0.001) and the target axes (subject M: *p* ≤ 0.002, subject J: *p* ≤ 0.001). And, as with the rank-1 angles, they were less than their maximum expected value, for both the source and target axes (subject M: p ≤ 0.002; subject J: p ≤ 0.001). These results confirm that neither a lower-order dimension, nor any linear combination of dimensions, was preserved from the awake to the anesthetized state. The rank-1 between state rotations were largely consistent across all area pairs (Fig. S5). A representational dissimilarity matrix (RDM) analysis confirmed that communication axes were distinct between states, and showed that axes were similar across epochs with vs without sensory stimulation (Fig. S6A-L).

As a secondary measure of subspace alignment between anesthesia states, we fitted reduced-rank regression models to one anesthesia state, then computed its accuracy (*R*^2^) in predicting data from a different state. This was performed separately for cross-state transfer of the source and target components of the fitted communication subspaces. For comparison, we normalized each cross-state *R*^2^ value to an analogous within-state *R*^2^ value obtained from cross-validated fitting and prediction within the same state. A value of 1 indicates perfect transfer of the fitted model between states, suggesting they both use the same subspace for communication. A value of 0 indicates no between-state transfer, suggesting they use completely independent subspaces for communication.

We found that the fitted communication subspaces transferred poorly between states. Normalized *R*^2^ values ranged from ∼0.07–0.50 (Fig. 5C,D). This was the case for both rank-1 (Fig. 5C) and rank-3 (Fig. 5D) models, for both source (Fig. 5C,D, left plots) and target (Fig. C,D, right plots) subspaces, and for both transfer from awake to anesthesia (blue) and from anesthesia to awake (red). All values were significantly less than 1 (subject M: p ≤ 0.002; subject J: p ≤ 0.001), indicating subspaces fitted to one state predicted the other state worse than cross-validated within-state fits. But all values were also greater than 0 (subject M: p ≤ 0.014; subject J: p ≤ 0.001), indicating some partial predictive transfer between states. These results provide confirmatory evidence that communication during awake and anesthetized states use largely distinct subspaces.

Together, these results suggest that the collapse of communication dimensionality under anesthesia is accompanied by a rotation of the remaining communication axis away from the awake subspace. This reorientation changes the population activity patterns that predict activity across areas. Thus, remaining interareal communication under anesthesia is organized along a different dominant direction from those identified during wakefulness.

### Under anesthesia, the strength of interareal communication was modulated by delta-band phase relationships between areas

Finally, we asked whether there was any relationship between previously reported effects of anesthesia on communication at the level of interareal phase synchrony between LFPs/EEG and our results showing effects on communication at the level of population spiking activity. We quantified phase relationships between each pair of cortical areas by estimating the overall area-level mean LFP for each area, extracting frequency bands of interest (delta [1–4 Hz], theta [4–8 Hz], and alpha [8–15 Hz]), and computing the relative phase within each band between each source/target pair. We fit reduced-rank regression models separately to spiking activity occurring at each source/target relative phase (discretized into 8 phase bins). At each relative phase, we quantified communication strength by the cross-validated *R*^2^ of the rank-1 reduced-rank model, the same measure of communication strength used in Fig. 2. To summarize these effects, we computed a phase alignment index: a weighted average of the cosines of each phase-bin angle, weighted by communication strength at that angle and normalized to range from −1 to +1 (see Methods). Values near +1 indicate communication is concentrated at in-phase (0°) relative phases, while values near −1 indicate communication concentrated at anti-phase (±180°). Communication strength that is independent of source/target relative phase would result in a value of 0.

Under anesthesia, communication between neural populations in different cortical areas was strongly coupled to the relative phase of their LFPs. We focus initially on the delta band, due to its strong association with anesthesia. Communication was much stronger at times when the source and target areas were aligned in delta phase than at times when they were in anti-phase (Fig. 6A, red; subject M: 0.0081 vs 0.0015, *p* ≤ 0.002; subject J: 0.022 vs 0.012, *p* ≤ 0.001). This modulation of communication strength by source/target relative phase was largely absent in the awake state (Fig. 6A, blue). We summarized these results with a phase alignment index, which confirmed that communication was stronger when interareal delta phase was aligned under anesthesia (Fig. 6C, red; subject M: +0.27, *p* ≤ 0.002; subject J: +0.23, *p* ≤ 0.001) and showed little to no phase modulation in the awake state (Fig. 6C blue; subject M: +0.04, *p* = 0.49; subject J: –0.09, *p* = 0.032). Incidentally, subject J showed a weak tendency toward stronger communication in the opposite, anti-phase direction. The difference in phase alignment indices between awake and anesthesia states was significant (subject M: *p* = 0.020; subject J: *p* ≤ 0.001).

**Figure 6.**
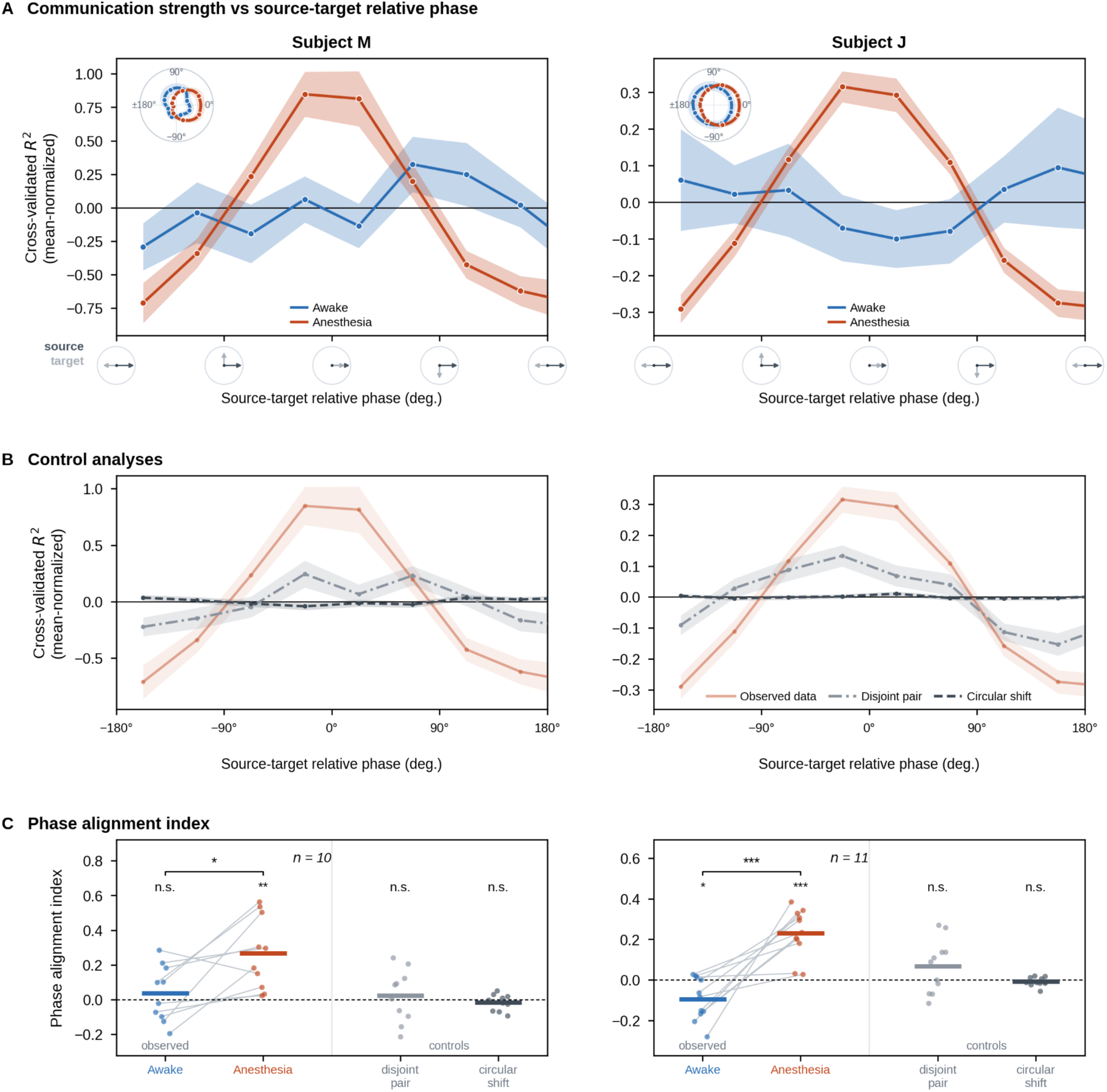
Interareal communication strength was modulated by relative phase of source and target LFPs. (**A**) Mean ± SEM interareal communication strength (cross-validated *R*^2^ of the rank-1 regression model,normalized to its mean across phases) as a function of delta-band LFP relative phase between source and target areas, separately for awake (blue) and anesthesia (red) states. Schematics at bottom depict relative phase of source (black arrow) and target (gray arrow). Inset: Same results plotted as polar plot. Population-spiking-level communication strength was strongest when source and target area delta rhythms were aligned in phase (0°) and weakest when they were in anti-phase (±180°). (**B**) Same plots for control analyses. Black: random circular trial shift of LFP data against spiking data. Gray: analysis repeated with LFP and spiking data from distinct area pairs, to control for global LFP effects. (**C**) Phase alignment index summarizing the degree to which communication is modulated by phase. Values indicate modulation during anesthesia (red) but not during the awake state (blue). The phase modulation effect was abolished when phases were taken from areas not used to measure spiking communication strength (gray) or when trials were shuffled between LFP and spiking data (black).

To rule out alternative explanations for this result, we performed several control analyses. To control for any differences in the overall distribution of relative phase, we circularly-shifted trial labels between the spiking and LFP phase data. This breaks their trial-by-trial correspondence while preserving each signal’s own statistics. Under this control the in-phase modulation under anesthesia remained significantly above its surrogate null in both animals (subject M: observed +0.267 vs null −0.016, *p* ≤ 0.002; subject J: +0.231 vs −0.008, *p* ≤ 0.001), whereas in the pre-anesthesia awake state it did not differ from the null in subject M (*p* = 0.63), and in subject J it departed from the null weakly in the opposite, anti-phase direction (*p* = 0.032). To rule out the possibility that the effects are due to global LFP fluctuations not specific to a given source/target pair, we repeated the analysis, but with relative LFP phase taken from the two areas *not* used to estimate population-spiking communication strength. This control analysis abolished the significant effect of delta phase under anesthesia (Fig. 6BC; subject M: +0.02, *p* = 0.70; subject J: +0.07; *p* = 0.15) and produced significantly smaller alignment index values than the true LFP/spiking data pairings (*p* = 0.049 and 0.010 for subjects M and J). This indicates that global LFP fluctuations across all areas are unlikely to account for our results. These control analyses suggest our results reflect a specific modulation of communication between neural populations by the relative phase of their delta-band LFPs.

There was also weaker, but significant, modulation of communication strength by source/target relative phase in the theta band (subject M: +0.17, *p* = 0.010; subject J: +0.16, *p* ≤ 0.001; Fig. S7) and in the alpha band (subject M: +0.14, *p* = 0.049; subject J: +0.12, *p* ≤ 0.001). Modulation was strongest in delta and progressively weaker in theta and alpha. The difference in communication strength between in-phase and anti-phase times was smaller in theta (subject M: 0.0054 vs 0.0036, p = 0.010; subject J: 0.020 vs 0.014, p = 0.003) and did not reach significance in alpha (subject M: 0.0055 vs 0.0035, p = 0.13; subject J: 0.018 vs 0.015, p = 0.067).

In contrast to communication strength, other measures of interareal population communication were not clearly modulated by source/target relative LFP phase. Communication dimensionality (*q\**) did not significantly vary with source/target relative phase (none of the 12 band × state × subject in-phase vs anti-phase contrasts reached *p* < 0.05).

The orientation of the top communication axis changed only weakly across relative phases. We quantified this with an orientation index: the mean absolute cosine between the rank-1 source axes fitted separately within each phase bin. This has a value of 1 if the axis is identical in every relative phase and 0 if those axes are mutually orthogonal. The observed values suggested marginally larger reorientations (lower index values) than expected from chance, based on a circular-shift null distribution, in both awake and anesthetized states (awake: 0.439 observed vs 0.447 chance, *p* = 0.63 for subject M, 0.493 vs 0.518 *p* = 0.042 for subject J; anesthetized: 0.594 vs 0.610, *p* = 0.027 for subject M, 0.709 vs 0.720, *p* = 0.042 for subject J). Relative phase thus had only a weak and inconsistent effect on the activity patterns supporting interareal communication

Taken together, these results indicate that, under propofol anesthesia, the moment-to-moment strength of interareal communication at the level of population spiking activity is modulated by the relative phase of source and target LFPs, particularly in the delta band. Communication is strongest when source and target oscillate in phase and weakest when they are in anti-phase.

## Discussion

Our results show that propofol anesthesia profoundly, but reversibly, altered communication between neural populations in different cortical areas. During anesthesia-induced loss of consciousness, cortical communication became stronger but much less complex. Areas that normally used multiple communication subspaces (distinct population activity patterns) to interact with their communication partners collapsed down toward a single dimension of communication, broadcast to all areas. The remaining communication dimension under anesthesia was also qualitatively different, reflecting different population patterns mediating communication than in the awake state. Finally, we found that under anesthesia, the strength of communication between neural populations was modulated by the phase alignment of their associated low-frequency delta (1–4 Hz) oscillations.

A prominent hypothesis proposes that anesthesia-induced unconsciousness is mediated by a disruption of long-range cortical communication^3–5^. Deep propofol anesthesia is marked by a shift from high-frequency to low-frequency activity^3,4,6,7,25^, which is also true for other anesthetic agents^5,26^. This could disrupt cortical communication by replacing the higher frequency dynamics associated with cognitive function^27–29^. Anesthesia also misaligns LFP phase relationships between different cortical areas, which would reduce cross-area influence^3,5,10,30–32^. Control-theory-based analyses have shown that this corresponds to an anesthesia-induced decrease in the ability of cortical areas to control other areas’ activity^33^. This is also consistent with the finding that, under anesthesia, signals reflecting sensory stimuli are not propagated from sensory cortex to higher-level cortical areas^12,13,34^.

Our results provide crucial new evidence for the communication-disruption hypothesis at the level of neural population spiking activity. They reveal *how* communication between neural populations changes under anesthesia. Based on previous work, a straightforward hypothesis might be that cortical communication is reduced in strength or abolished. Our results suggest this is not the case. Population activity in sampled source areas was actually more predictive of target areas under anesthesia than in the awake cortex. This suggests that communication was, if anything, stronger under anesthesia. But anesthesia dramatically altered the complexity and pattern of cortical communication. Previous studies of resting-state hemodynamic correlations have also found anesthesia-induced reductions in complexity of long-range interactions, which renders functional connectivity more similar to large-scale structural connectivity^9,10^.

To understand why the changes to interareal communication we observe might lead to loss of consciousness, it is instructive to situate them within the broader literature investigating neural communication during normal conscious cognitive states. Many studies have provided evidence that interareal communication occurs within communication subspaces, low-dimensional patterns of neural population activity that are uniquely effective in driving activity in another cortical area. Though exact estimates vary, these studies consistently find that normal interareal communication is optimally accounted for by a small number of dimensions (but greater than one)^16–18,22^. This is consistent with our finding of ∼2–5 dimensions between cortical areas in the pre-anesthesia awake state. In contrast, our results showing a collapse down to roughly a single dimension of communication under anesthesia seem clearly outside the distribution of values found during normal cognition.

A proposed key benefit of communication via low-dimensional subspaces is that a given area can use distinct subspaces to selectively route information to different targets, which has been demonstrated in multiple studies^16,17,19^. This multiplexing could allow for processing of multiple simultaneous streams of information and for dynamic cognitive flexibility. We found that anesthesia reduces this multiplexing capacity by collapsing the communication dimensions driving different target areas closer together. This reduction in multiplexing may thus reduce the capacity for complex cognition, which may be related to the loss of consciousness induced by anesthesia.

Communication subspaces have often been framed as a broad hypothesis for interareal communication that stands in contrast to another prominent hypothesis, communication through coherence^17,20^. Communication through coherence posits that areas are better able to communicate when they oscillate in phase with one another, aligning the timing of their maximal excitability and thus the efficacy of a source area in driving a target area^28^. We found that phase alignment of oscillatory activity enhances the strength of the communication subspaces during anesthesia. This suggests that perhaps these two ideas on cortical communication might be best viewed as complementary rather than competing. Similar interactions between oscillatory coherence and subspace communication were predicted by recent theory^35^, and seem a fruitful avenue for further research.

In summary, our results confirm and extend the idea that anesthesia disrupts normal long-range cortical communication to the level of population spiking activity. They show that anesthesia-induced unconsciousness corresponds to a dramatic reduction in complexity and qualitatively different cortical communication from the conscious awake state.

## Methods

### Experimental subjects

Three adult rhesus macaque monkeys (*Macaca mulatta*) participated in these experiments. Two of these non-human primate (NHP) subjects participated in the main experiments reported (subject M: female, 8 years, ∼6.6 kg; subject J: male, 14 years, ∼13.0 kg). A third subject participated in the confirmatory experiment reported in Supplementary Fig. S2 (subject L: female, 18 years, ∼10 kg). All NHPs were pair-housed on 12 hr day/night cycles and maintained in a temperature-controlled environment (80° F). All procedures followed the guidelines of the MIT Animal Care and Use Committee (protocol number 0619-035-22) and the US National Institutes of Health.

### Datasets

The current work represents a reanalysis of two datasets previously used to show the effects of propofol-induced anesthesia on: spike rates, oscillatory power, and oscillatory synchrony^4^; traveling waves in LFPs^36^; encoding of sensory signals^12^; encoding of sensory predictions and prediction errors^13^; and destabilization of LFP activity^25,33^.

### Experimental design

#### Anesthesia

We quantified neural communication before, during, and after propofol anesthesia-induced unconsciousness in NHPs. For the main reported experiments, we collected a total of *n* = 21 experimental sessions (*n* = 10 for subject M, *n* = 11 for subject J). Each experimental session began with ∼20–50 min of an awake pre-anesthesia baseline state. Subjects were then given a high intravenous induction dose of propofol for 30 min (0.58 mg/kg/min for subject M, 0.28 mg/kg/min for subject J). Propofol infusion was then reduced to a lower maintenance dose for 30 min (0.32 mg/kg/min for subject M, 0.08 mg/kg/min for subject J), mimicking anesthesia use during typical surgical procedures. Finally, anesthesia infusion was stopped, and subjects were monitored during recovery for ∼30–60 min. In pilot experiments, anesthesia doses were titrated to produce similar somatophysiological effects across subjects. All doses were intended to produce consistent deep propofol-induced unconsciousness, which was confirmed by examining heart rate, EMG, and lack of response to external stimuli^4^. Here, we focus on the maintenance-dose anesthesia state, which supplied more stationary data over longer time periods. Reported effects were typically similar for the initial induction phase. For the confirmatory experiments reported in Fig. S2 (subject L), similar anesthetic protocols were used (anesthesia induction: 0.28 mg/kg/min for ∼10–15 min; anesthesia maintenance: 0.14 mg/kg/min for ∼45–65 min).

#### Passive sensory paradigm

Throughout the full sequence of awake and anesthetized states, we regularly delivered sparse (∼5 s inter-trial interval) passive sensory stimulation (Fig. 1C). Each trial, one of two distinct auditory tones was presented for 500 ms, followed by a 500 ms blank delay period, then (for one of the tones; Fig. 1C, “Sequence 1”) a brief tactile air puff to the face. On some additional trials, an air puff was delivered without a preceding tone; these trials were not included in the current analyses. For the confirmatory experiments (Fig. S2), we used a passive auditory “oddball” paradigm, in which 5 tones were presented each trial, with the final tone occasionally being of different pitch^13^.

We treated trials of both these passive sensory paradigms as independent observations in our reduced-rank regression analyses. Throughout the main text, we report results computed from the inter-trial interval just prior to each set of presented stimuli (“pre-stimulus” epoch), which provided the most data, as it was present for all trials. For the main findings, similar results are presented for the peri-stimulus epochs in the Supplement.

#### Neural data collection

Continuously through the full sequence of anesthesia states, we sampled population spiking and LFP activity across four cortical areas: ventrolateral prefrontal cortex (vlPFC), frontal eye fields (FEF), area 7A/7B of posterior parietal cortex (PPC), and auditory cortex in the superior temporal gyrus (STG). Both types of signals were recorded from the same 64-electrode “Utah” arrays chronically implanted in each area (8 ⨉ 8 layout, 400 μm spacing, 1 mm length, iridium oxide contacts; Blackrock Microsystems), for a total of 256 electrodes per subject. Recordings were referenced to low-impedance subdural wires (separate reference wires for vlPFC/FEF and PPC/STG). Spiking data was sampled at 30 kHz, bandpass filtered at 250 Hz to 5 kHz, and manually thresholded. LFPs were sampled at 30 kHz, low-pass filtered at 250 Hz, digitized, and downsampled to 1 kHz (Cereplex E headstages and Cerebus Digital Acquisition system, Blackrock Microsystems). Spikes were sorted offline into single units by manually clustering waveforms based on their amplitude, shape features, and projections onto their top principal components (Offline Sorter, Plexon).

Across all sessions, the average (± SD) number of neurons sampled for each area were: 140.8 ± 10.1 vlPFC, 47.4 ± 7.0 FEF, 34.2 ± 2.7 PPC, 4.0 ± 2.5 STG for subject M; 84.9 ± 5.6 vlPFC, 84.2 ± 7.8 FEF, 135.9 ± 4.3 PPC, 93.7 ± 19.1 STG for subject J. Because of the low count for STG in subject M, we chose to not analyze this data, following previous publications from this dataset^12^. Subject M’s pooled data thus reflects only vlPFC, FEF, and PPC.

For the confirmatory experiments (Fig. S2), acutely-inserted linear probes (16 contacts with 200 μm spacing or 32 contacts with 100 μm spacing; U/V probes, Plexon, Dallas, TX) were used to sample neuronal activity from all cortical layers within the same set of areas sampled in the main experiments. Each session, 4–6 probes were used, resulting in a total of 96–128 electrode contacts per session. Recordings were referenced online to the probe shaft. Recording methods were otherwise as described above.

#### Data selection

All analyses were performed initially across repetitions of the passive sensory stimulation paradigm (“trials”). We defined anesthetic states for our analyses to maximize periods with relatively stationary levels of consciousness. The pre-anesthesia awake period included all trials before anesthetic infusion onset (∼133 trials/session, range 125–149). The anesthesia state included all trials during the lower maintenance dose of propofol (Fig. 1B; ∼229 trials/session, range 206–244). For the recovery state, we used only the final 50 trials in each session to avoid any nonstationarity due to emergence from anesthesia. In all sessions, this was well after the behaviorally-determined return of consciousness^4^.

To ensure that results were not confounded by trial number, trial counts were matched across states within each session and sensory-paradigm epoch. Trials from all compared states were randomly subsampled down to the smallest per-state trial count available within that session and epoch. Note that trial counts differed across epochs of the sensory paradigm, as not all epochs were defined on all trials (Fig. 1C). Trials in which the air puff was delivered without a preceding tone (not depicted in Fig. 1C) were excluded from the analyses. Because the recovery-state trial count was always the smallest, the matched trial count was equal to the number of recovery trials: 50 trials for the pre-stimulus and tone epochs and 20–31 (median 26) for the delay and air puff epochs, which are defined only on trials containing both a tone and an air puff (Sequence 1 in Fig 1C; ∼50% of the analyzed trials). Random trial subsampling was repeated three times, and values were averaged across them.

#### Data preprocessing and postprocessing

Spike rates were computed within 0.4–0.5 s epochs aligned to events within the passive sensory paradigm: a pre-stimulus epoch (0.5 to 0.05 s just before any sensory stimulation), an auditory tone stimulation epoch (0–0.5 s after auditory stimulus onset), a delay epoch (0.5 s between the auditory and tactile sensory stimuli), and a tactile air puff epoch (0–0.4 s after air puff stimulus onset). For all the main results, we focus on the pre-stimulus epoch. Reported results were largely similar across all epochs (Supplementary Fig. S1,S6). Computed spike rates were variance stabilized by the square-root transform before any further analysis.

Before each regression, the mean across trials of each neuron’s transformed spike rate was subtracted, separately within each anesthetic state and epoch. This removes the trial-averaged evoked response in each epoch, so that the regression captures trial-to-trial covariation between areas rather than shared stimulus-locked responses. Under cross-validation, this mean was estimated from the training trials only and subtracted from both training and test trials.

To remove any line noise from the LFPs, we estimated the noise at 60 Hz and harmonics by fitting the data on each channel with a temporally adaptive sine function at each given frequency. The fitted sinusoids were then subtracted from the data.

Unless otherwise noted, most results were initially computed separately within each area or directed area pair, then pooled (typically averaged) across all sampled areas/pairs. This resulted in a single pooled observation for each session and anesthesia state, which were used for most statistical testing. Reported results were largely consistent across area pairs (Fig. 2C,4B,S6C).

#### Reduced-rank regression and communication dimensionality q*

We modeled interareal communication using reduced-rank ridge regression (RRR)^15,17–19,21,22^, a subtype of multivariate regression. In general, multivariate regression explains activity within a target neural population *Y* ∈ *R^N^*^×*q*^ in terms of a source neural population *X* ∈ *R^N^*^×*p*^ and a set of multivariate weights *B* ∈ *R^p^*^×*q*^ that map source activity onto target activity: *Y*∼*XB*, where *N* is the number of observations (here, trials of the passive sensory paradigm), and *p* and *q* are the number of neurons in the source and target populations, respectively. Ridge regression adds an L2 (ridge) penalty that penalizes larger weights, helping to avoid overfitting.

Critically, reduced-rank regression assumes that communication is mediated through a smaller set of latent dimensions much less than the maximum rank: *r* ≪ *r_max_* (*r_max_* = *min*(*p*, *q*)). This means that the weight matrix (Fig. 1A, *B*) mapping source onto target population activity can be reduced, with little loss of predictive accuracy, to a low-rank combination of a few dimensions for both the efferent mapping from the source (Fig. 1A, green, *U*) and the afferent mapping onto the target (Fig. 1A, orange, *V*). Intuitively, a small set of activity patterns across the source population drives a small set of activity patterns in the target population.

Following Wu & Pillow (2025)^15^, we first compute the full-rank ridge regression solution via the normal equation: *B_full_* = (*X*^T^*X* + *αI*)^-1^*X*^T^*Y*, where *α* is the scalar parameter setting the strength of the ridge penalty and *I* is the *p* × *p* identity matrix. Then, we compute the principal components *Φ* ∈ *R^q^*^×*r*^*^max^* of the optimal linear predictor *XB_full_* (in practice, this is computed efficiently using the eigendecomposition of its covariance matrix: 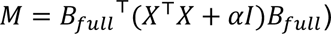. Finally, we project the ridge regression solution onto the top-*r* principal components *Φ_r_* ∈ *R^q^*^×*r*^, resulting in the rank-*r* weight matrix 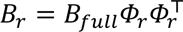.

The final fitted weight matrix *B_r_* ∈ *R^p^*^×*q*^ describes the full low-dimensional mapping from source to target. It can also be decomposed via SVD into orthonormalized components related to the efferent mapping out of the source *U_r_* ∈ *R^p^*^×*r*^ and the afferent mapping onto the target *V_r_* ∈ 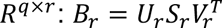, where *S_r_* is the diagonal matrix of singular values. This decomposition is used in our analyses of communication dimension reorientation and multiplexing, as described in later sections.

To optimize the ridge hyperparameter *α*, quantify model goodness of fit, and estimate the communication dimensionality *q*^∗^, we computed the cross-validated reduced-rank prediction *Ŷ* and the resulting *R*^2^:

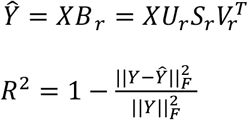

where ||. ||_F_^2^ is the squared Frobenius (matrix) norm. Cross-validated *R*^2^ is referenced to the training mean in both numerator and denominator. The ridge penalty parameter *α* was chosen by cross-validation (10-fold cross-validation over *α* ∈ *logspace*(−2,4,20); custom function select_alpha), taking the largest *α* within one SEM of the highest *R*^2^.

The communication dimensionality *q*^∗^ is the smallest rank whose cross-validated *R*^2^ is within one SEM of its maximum (1-SEM rule from ref^17^, evaluated by 5-fold cross-validation repeated 5× with training-mean centering). The SEMs and resulting *q*^∗^ values were computed across cross-validations, separately for each session. The presented results reflect the mean ± SEM of these per-session *q*^∗^ values across sessions. Note that *q*^∗^ is undefined when cross-validated *R*^2^ never exceeds 0. In the rare cases where this occurred (59/3072 total fits), we set *q*^∗^ = 0. These instances were mainly concentrated in conditions with fewer trials: the recovery state (48/59) and the epochs other than the pre-stimulus one (53/59). In the pre-stimulus epoch used for the main results only 6/768 fits were undefined and none in the awake state.

#### Randomization tests for *R^2^*

To test whether the predictive accuracy of the fitted source→target mapping (*R*^2^) is different from that expected simply by chance, we synthesized a null distribution that eliminates the trial-by-trial source-target (*X*-*Y*) correspondence that defines communication, but otherwise leaves the individual statistics of the source and target intact^17^. We used two different randomization methods to create null distributions: (1) randomly permuting trials in the target data relative to the source, which we refer to as an i.i.d. shuffle because it preserves the covariance structure of source and target data; and (2) circularly shifting trials in the target data relative to the source by a random offset, which preserves not only each population’s own covariance structure, but also any slow across-trial drift. For both methods, we used the value of the ridge parameter α estimated from the real data. For each session, state, sensory-paradigm epoch, and area pair, we recomputed the statistics of interest (communication dimensionality *q*^∗^, cross-validated *R*^2^ at rank *q*^∗^) on *N* = 200 random realizations under each randomization method, and compute a one-sided *p* value as (*k*+1)/(*N*+1), where *k* is the number of randomized values equal to or exceeding the observed value^37^.

#### Control for overall spike rates

To confirm that the decrease in communication dimensionality was not simply due to the well-known overall decrease in spiking under propofol anesthesia^4^, we recomputed dimensionality after spikes were randomly removed so that each neuron had the same mean spike count in the two states compared (Fig. S3). Specifically, for comparisons between the awake or recovery state and the anesthesia state, spikes in the state with higher overall spike count were randomly deleted to match the count in the lower-count state (almost always the anesthesia state). This resulted in a mean reduction to 6.6% (subject M) and 14.8% (subject J) of the original spike counts in the awake state, and to 9.2% (subject M) and 20.1% (subject J) in the recovery state (in the anesthesia state, rate were only reduced to a mean of >= 98.7% their original value). RRR fits and computation of q* were recomputed on this rate-matched data, and averaged over 4 random spike subsamplings.

To determine whether interareal communication remained measurably better than chance in this rate-matched data, we compared goodness of fit (*R*^2^) values between the actual rate-matched data and that same data with trial labels permuted between each area pair, as above. Communication remained significantly greater than chance in the awake state in subject J *R*²: p ≤ 0.001; q*: p ≤ 0.001), but not in subject M (*R*²: p = 0.85) nor in the recovery state in either subject (subject M, *R*²: p = 0.77; subject J, q*: p = 0.10). Thus, as a secondary control, for these states we determined the minimum ratio of per-neuron anesthesia-state overall spike counts that still resulted in significantly greater than chance population communication (i.e. *R*^2^*_rate_*_-*matc*ℎ*ed*_ > *R*^2^*_rate_*_-*matc*ℎ*ed*,*s*ℎ*uffled*_, at *p* < 0.05). The resulting ratios to the spike count during anesthesia were: 4.76x (subject M awake), 4.76x (subject M recovery), and 1.19x (subject J recovery). At these spike counts, q* remained higher in the awake and recovery states than during anesthesia in every session (p ≤ .002). Taken together, these controls suggest the reduction in communication dimensionality is unlikely to be simply due to the reduction in spike rates.

### Communication fraction and concentration ratio

To quantify the strength of interareal communication, we computed the communication fraction^15^, the fraction of target-population variance carried by the communication channel (projection of the source data onto the fitted communication weight matrix). This is computed as: *CF* = *Trace*(*B*^T^Σ*_X_B*)/*Trace*(Σ*_Y_*), where *B* is a fitted multivariate regression weight matrix, and Σ*_X_* and Σ*_Y_* are the covariance matrices of the source and target data, respectively. This was computed in a cross-validated (5-fold) manner: The weight matrix *B* was fit to training data, and the covariance matrices Σ*_X_* and Σ*_Y_* were computed on test data. For the results showing overall communication strength (Fig. 3A), we evaluated the communication fraction at the fitted full-rank weight matrix *B_full_* (i.e. where rank *r* = *min*(*p*, *q*)). The communication fraction ranges from 0 (no target variance is explained by communication from the source) to 1 (all target variance is explained by communication from the source).

To evaluate how concentrated interareal communication was within the top communication dimension, independent of its overall strength, we computed a “concentration ratio” (Fig. 3B). This is the ratio of the communication fraction evaluated on only the top communication dimension 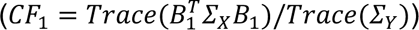 to the communication fraction evaluated on the full-rank weight matrix 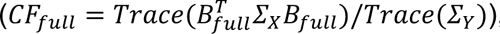, as described above. We refer to their ratio *CF*_1_/*CF_full_* as the “concentration ratio”. It ranges from 1/*r_max_* (indicating communication is spread evenly across all dimensions) to 1 (indicating communication is fully concentrated within the first dimension).

### Communication multiplexing index

Following MacDowell et al. (2025)^19^, we quantified the degree that cortical communication is multiplexed—whether areas use distinct or similar activity patterns to communicate with different communication partners—as the effective dimensionality of its full set of rank-1 communication axes across all partners. For every directed area pair, we fit a rank-1 ridge reduced-rank regression model. As described above, we decomposed each fitted rank-1 weight matrix *B*_1_ via SVD into a source-side axis *U*_:,0_ and a target-side axis *V*_0,:_. For each source area, we then concatenated the rank-1 axes reflecting efferent connections to all its target areas into a source efferent matrix with one column *U*_:,0_ per target: *P_efferent_* ∈ *R^p^*^×*k*^, where *p* is the number of units in that area and *k* is the number of communication partners (i.e. the other recorded areas). For each target area, we analogously concatenated the axes corresponding to afferent connections from all its source areas into a target afferent matrix with one column *V*_0,:_ per source: *P_afferent_* ∈ *R^p^*^×*k*^. We then quantified the number of independent dimensions in these two matrices as their effective dimensionality, using the participation ratio^38^: 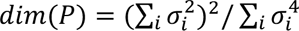 over the singular values *σ_i_* of *P*. We refer to the resulting values computed from *P_efferent_* and *P_afferent_* as the “efferent multiplexing index” and “afferent multiplexing index”, respectively. Both indices range in [1, *k*] for *k* communication partners (targets or sources), with 1 corresponding to communication axes perfectly aligned across all partners (a single shared broadcast) and *k* corresponding to perfectly orthogonal axes (fully multiplexed).

To estimate the multiplexing index values expected by chance, given the covariance structure of each individual area, we used a Monte Carlo method^24^ to generate random subspaces from the activity space occupied by the real neural data, but with no interareal relationship. For each area and anesthetic state, we estimated the empirical covariance 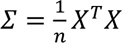, and computed its eigendecomposition Σ = *USU^T^*. We then paired the observed eigenvectors *U* ∈ *R^p^*^×*p*^ and eigenvalues *S* ∈ *R^p^*^×*p*^ with a set of *k* random weight vectors *V_rand_* ∈ *R^p^*^×*k*^ drawn randomly from a unit normal distribution with mean = 0 and variance 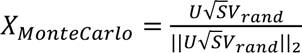. This process produces *k* random unit axes whose directions follow a given area’s own real activity covariance structure. This was performed independently for each area, so there was only a chance level of communication across areas. The resulting random Monte Carlo sampled subspaces were input to the same multiplexing index analysis as the actual observed data. This was repeated for 200 random samples.

### Communication subspace geometry

This analysis aimed to quantify the degree to which communication subspaces were aligned or reoriented between the awake and anesthetized states. For each state, we fitted rank-*r* multivariate regression weights *B_r_* to the data from each area pair. In separate analyses, we fitted either rank-1 (*B*_1_, fitting just the single top communication dimension; Fig. 5A) or rank-3 (*B*_3_, matching the mean optimal rank for the awake state; Fig. 5B) weight matrices; results were qualitatively similar for both ranks. For each, we decomposed the fitted weight matrix *B_r_* into orthonormal source-side and target-side subspaces, *U_r_* and *V_r_*. We then measured, separately for the source and target subspaces, the angle between the subspace estimated during the pre-anesthesia awake state and the subspace within each other state.

The angles between subspaces were measured as the principal angles between them. For orthonormal subspaces *Q_a_*, *Q_b_* fitted in states *a* and *b* respectively, principal angles were calculated as *θ_j_* = *arccos*(*s_j_*), where *s_j_* are the singular values of *Q_a_^T^Q_b_*. For rank-1 subspaces (a single axis), this reduces to the familiar vector angle formula between normalized axes *u_a_* and *u_b_*: θ = *arccos*(|*u_a_^T^u_b_*|). For the angle between a rank-1 and a rank-3 subspace, this reduces to the angle from a unit anesthesia axis *u* to the span of the awake rank-3 subspace as ϕ = *arccos*(||*Q^T^_awake_u*||). We measured the rank-1 angle *θ* to ask whether the anesthesia axis aligns with the leading awake axis. The angle *φ* addresses the question of whether the anesthesia axis aligns with *any* direction within the awake rank-3 subspace (including combinations of its dimensions).

### Cross-state predictive transfer

As a secondary measure of subspace alignment, we computed predictive accuracy using a communication subspace fitted to one state and tested on another. For each session, state, sensory-paradigm epoch, and area pair, we fitted rank-1 and rank-3 models and decomposed them into source and target subspaces, as above. We then evaluated the cross-state predictive accuracy, where the weight matrix fitted to one state was restricted to the source or target subspace fitted to the other state, in both directions: awake-to-anesthesia and anesthesia-to-awake. This was compared to the cross-validated prediction from models fitted and tested on the same state.

Trials for each state were subsetted into training and held-out testing sets. For a state *s*, let *B_s_*_,*train*_ be the rank-*r* weight matrix fitted to its training subset trials, and *U_s_*_,*train*_ and *V_s_*_,*train*_ its corresponding orthonormal source and target subspaces, respectively. To predict state *s* using the subspaces of the other state *s*′, *B_s_*_,*train*_ was projected onto the source or target subspace fitted to the training subset of state *s*′, without refitting. Throughout, *X_s_*_,*test*_ and *Y_s_*_,*test*_ denote held-out source and target spike counts after subtraction of the per-neuron means over the state *s* training trials.

Thus, the source-subspace cross-projected prediction of the test data in state *s* was:

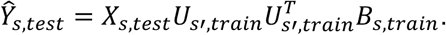

The corresponding target-subspace cross-projected prediction of the test data in state *s* was:

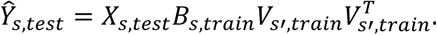

*B_s_*_,*train*_ was fitted on the training trials of state *s*, and *U_s_*_′,*train*_ and *V_s_*_′,*train*_ on an equal number of training trials of state *s*′ . Note that simply replacing each *B* with *U* and *V* fitted to different data subsets would have resulted in an ambiguity due to a lack of constraints on the signs and rotations of the columns of *U* and *V*. This was obviated by projecting the predictions onto *UU^T^* and *VV^T^*, which only depend on the fitted subspaces and return *B_s_*_,*train*_ exactly.

All predictions were scored on identical state-*s* test trials using

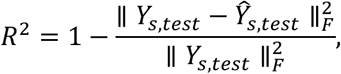

where the denominator is the held-out variation about the training mean. The squared Frobenius norms summed over trials and target neurons. Negative scores and losses were retained. Scores were averaged across cross-validation splits within area pairs, then across area pairs within each session. The cross-state transfer *R*^2^ was normalized to the within-state *R*^2^ within each session, after averaging over area pairs.

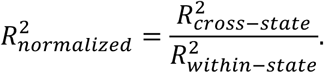

Plotted values (Fig. 5C,D) are means ± SEMs of these per-session ratios. This analysis used five-fold cross-validation, randomly repeated three times.

Note that this analysis was performed only between the awake and anesthetized states, due to the fewer trials available in the recovery state and the requirement for splitting trials for cross-validation in this analysis.

### Representational similarity analysis of subspace rotation

To quantify the degree to which alignment between communication subspaces was associated with anesthesia state vs. sensory paradigm epoch, we performed a representational similarity analysis on subspace alignments. For each session, anesthetic state, stimulus-paradigm epoch, and directed area pair, we fitted rank-1 and rank-3 reduced-rank models and extracted source and target subspaces *U* and *V*, respectively.

For each session and area pair, we then computed dissimilarity between the subspaces fitted to all pairs of anesthetic states and paradigm epochs, separately for source and target, as the principal angle at rank one or the mean of the three principal angles at rank three. These values were assembled into a representational dissimilarity matrix (RDM) of size [(states*epochs) × (states*epochs)]. The unique off-diagonal values (i.e. within one triangle of the full matrix) were regressed on two indicator templates reflecting differences between states and differences between epochs (Fig. S6), respectively, using ordinary least squares with an intercept:

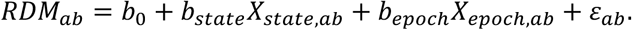

Here, *a*, *b* index state/epoch conditions; each indicator is 1 when the corresponding state or epoch differs and 0 otherwise. The term *ε_ab_* is the residual. The fitted coefficients *b_state_* and *b_epoch_* describe associations of state and epoch with subspace dissimilarity. For each session, fitted coefficients were averaged over area pairs; their difference was assessed across sessions.

Unlike the epoch-specific RRR fits above, these analyses used identical sensory paradigm trials across all four epochs within each state (i.e. “Sequence 1” in Fig. 1C), with counts matched between states (58–84 trials/state). Within each session, all conditions used the same neurons (those with nonzero variance in the awake pre-stimulus epoch), the same scaling (each neuron’s activity divided by its awake pre-stimulus standard deviation), and one ridge penalty α per area pair, selected on the awake pre-stimulus data; each condition was centered on its own mean

### Modulation of communication strength by interareal relative phase

To relate interareal communication at the level of population spiking activity to the phase of local field potentials (LFPs), we fitted and evaluated reduced-rank regression models separately on spiking data occurring at different relative phases of source and target area LFPs.

Instantaneous relative phase.

First, we quantified the instantaneous band-limited relative phase between the overall LFP signals in a pair of cortical areas. To summarize the area-level LFP *ℓ*(*t*) in each area, we initially averaged LFPs across all electrodes within each area. We then extracted frequency bands of interest *ℓ_band_*(*t*) by band-pass filtering the LFP with a zero-phase 4th-order Butterworth filter. The filter was applied once to the entire continuous session recording. Results were equivalent with an ideal band-pass implemented by zeroing out-of-band Fourier coefficients. The bands sampled were delta (1–4 Hz), theta (4–8 Hz), and alpha (8–15 Hz). We then Hilbert transformed each band-limited signal to generate the analytic signal *z*(*t*) = *ℓ_band_*(*t*) + *i H*[*ℓ_band_*](*t*), and computed its instantaneous phase *φ*(*t*) = *arg*(*z*(*t*)). Finally, we computed the relative phase between each pair of areas as: ∆ϕ = *arg*(*e*^*i*(*ϕ_source_*−*ϕ_target_*)^). This value is 0 when the two areas are perfectly aligned in phase, and ±*π* when they are perfectly in anti-phase.

### Phase binning of spike activity

We next measured neuronal spike rates in each area separately for different relative phases between that area and one of its communication partners (sources or targets). Spikes were first binned within time bins of 50 ms within the 500 ms pre-stimulus window preceding each sensory stimulation trial. To assign the resulting spike rates a relative-phase label, the relative phase with each other communication partner was binned into 8 partially overlapping bins, each 120° wide and with centers separated by 45°. Spike rates on each trial were then associated with all relative-phase bins they fell within. Because relative phase is non-uniformly distributed, the time bins falling within each phase window were randomly subsampled without replacement to the minimum count across the 8 windows (matched counts 159–602 for delta at 50 ms bins; 159–1224 across all band and bin-width configurations). Windows with fewer than 120 observations were dropped. Reduced rank regression models were then fitted as described above, separately for trials of spike rates within each phase bin.

### Phase-specific communication strength

To quantify the strength of communication between each pair of areas within each phase bin, we used the cross-validated variance explained by the fitted reduced-rank regression model. Within each phase bin, we fit the rank-1 ridge reduced rank regression model as described above and evaluated its *R*^2^ on held-out trials, using an identical procedure described in results above (5-fold cross validation with folds grouped by trial, so that time bins from the same trial were never split across folds; ridge penalty selected in the same way as described above and *R*^2^ referenced to the training mean.

### Phase alignment index

To summarize how communication strength was modulated by source/target phase alignment, we computed a phase alignment index. This was computed as the weighted average of the cosines of the 8 phase bins, each weighted by the modulation of communication strength at the given phase (difference of phase-specific strength from its mean across all phases) and normalized so that it is bounded:

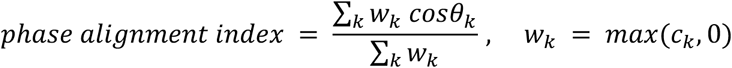

The phase alignment index ranges from +1 (all communication occurs when the area pair is in-phase, i.e. 0° relative phase) through 0 (independent of relative phase) to −1 (all communication occurs when the pair is in anti-phase, i.e. ±180° relative phase). Note that a weighted mean requires non-negative weights. Using the raw *c_k_* is ill-conditioned here because held-out strengths are small and can sum to zero. Thus, we rectify the weights at 0 before computing the weighted mean. Indices were computed per session, state, and area pair, then averaged over all area pairs in each session.

### Control analyses

To estimate the phase alignment expected by chance, we randomly circularly shifted trial labels for the LFP phases of both areas in a given pair together, relative to their (unshifted) spiking activity. This preserves the statistics of each area pair’s LFPs and their relationship, and of each pair’s spiking activity and their relationship, but selectively breaks the correspondence between LFPs and spiking activity. For each random shift, we recomputed the phase alignment index using the pipeline described, in the same cross-validated R² currency as the observed value. This was repeated 20 times for each session, anesthetic state, and area pair to estimate the null distribution. We used the mean *μ_null_*and standard deviation *σ_null_* across random shifts to compute a randomization z-score: *z* = (*G_obs_* − *μ_null_*)/*σ_null_* with *μ_null_*, *σ_null_*. This z-score was compared to zero in statistical testing of phase alignment.

Finally, we aimed to confirm that our results truly reflected modulation of population spiking communication by the relative phase between a given *pair* of areas, rather than a global signal common to all areas. Thus, we repeated the same analysis pipeline, but with the relative phase *Δφ* obtained from a distinct pair of recorded areas from the population spiking data {*X*, *Y*} used in the RRR fits. A common global signal would predict results similar to the veridical pairing; a true pairwise effect would predict no phase modulation in this control analysis. We refer to this as the “disjoint-pair” control.

### Orientation index

To ask whether relative phase changed which source dimension carried communication rather than how much was communicated, we fitted the rank-one source axis separately within each of the 8 relative-phase bins and computed the mean absolute cosine between all pairs of those axes. This index equals 1 when the axis is identical at every relative phase and 0 when the axes are mutually orthogonal. It was referred to the same circular-shift null used for the phase alignment index and compared across sessions with a paired Wilcoxon signed-rank test.

### General statistics

Unless otherwise noted, experimental sessions were treated as the independent observations (*n*) in our statistical testing. For each statistic of interest, unless otherwise noted, we computed the mean over all directed area pairs within each session, resulting in a single value for each session and state. We then performed statistical analyses on each subject separately (subject M: *n* = 10, subject J: *n* = 11). Unless otherwise noted, significance of pairwise differences (e.g. between states) was assessed using paired two-sided nonparametric Wilcoxon signed-rank tests, corrected for multiple comparisons where appropriate using the Benjamini-Hochberg false-discovery rate (FDR) procedure. Note that the minimum *p* values for *n* = 10 and *n* = 11 are *p* = 0.002 and *p* = 0.001, respectively, for two-sided tests and *p* = 0.001 and *p* = 0.0005 for one-sided tests. When the observed *p* values match these minimal values, they are reported as ≤ the respective *p* value. Omnibus differences across multiple conditions (e.g. across all 3 states) were tested with a nonparametric Friedman test.

## Acknowledgements

The authors thank Meredith K. Mahnke for assistance with NHP handling and data collection, Ayan S. White for assistance with spike sorting, and Adam Eisen for helpful insights on interareal communication. This work was funded by National Institute of Mental Health (NIMH) 1R01MH131715-01 (E.K.M.), NIMH R01MH11559 (E.K.M.), The Simons Foundation through The Simons Center for the Social Brain (E.K.M.), The Freedom Together Foundation (E.N.B. and E.K.M.), and The Picower Institute for Learning and Memory (E.N.B. and E.K.M.). This material is based upon work supported by the U.S. Department of Energy, Office of Science, Office of Advanced Scientific Computing Research, Department of Energy Computational Science Graduate Fellowship under Award Number DE-SC0024386 (A.G.B.). This report was prepared as an account of work sponsored by an agency of the United States Government. Neither the United States Government nor any agency thereof, nor any of their employees, makes any warranty, express or implied, or assumes any legal liability or responsibility for the accuracy, completeness, or usefulness of any information, apparatus, product, or process disclosed, or represents that its use would not infringe privately owned rights. Reference herein to any specific commercial product, process, or service by trade name, trademark, manufacturer, or otherwise does not necessarily constitute or imply its endorsement, recommendation, or favoring by the United States Government or any agency thereof. The views and opinions of authors expressed herein do not necessarily state or reflect those of the United States Government or any agency thereof.

## Supplementary

**Figure S1.**
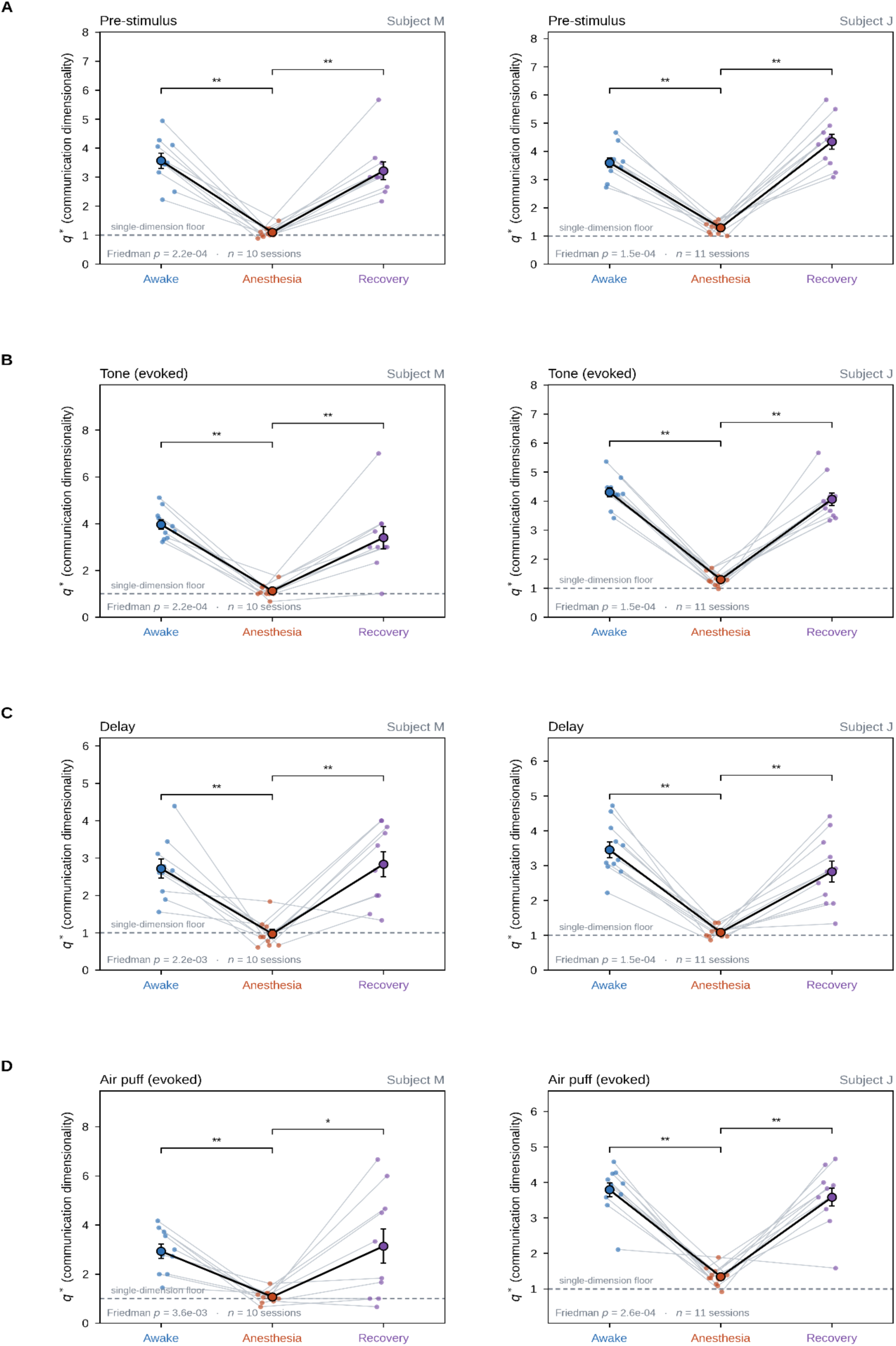
Anesthesia-induced communication dimensionality collapse is consistent across sensory stimulation conditions (related to Fig. 2). (**A**–**D**) Across-session mean ± SEM of estimated communication dimensionality (*q\**) across anesthesia states, for both subjects, and for different time epochs of ongoing sensory stimulation paradigm: (**A**) Pre-stimulus inter-trial epoch (copied from main text Fig. 2B); (**B**) Auditory tone peri-stimulus epoch; (**C**) Inter-stimulus delay epoch; (**D**) Tactile air puff peri-stimulus epoch. The reversible dimensionality reduction under anesthesia is largely consistent across epochs with and without sensory stimulation.

**Figure S2.**
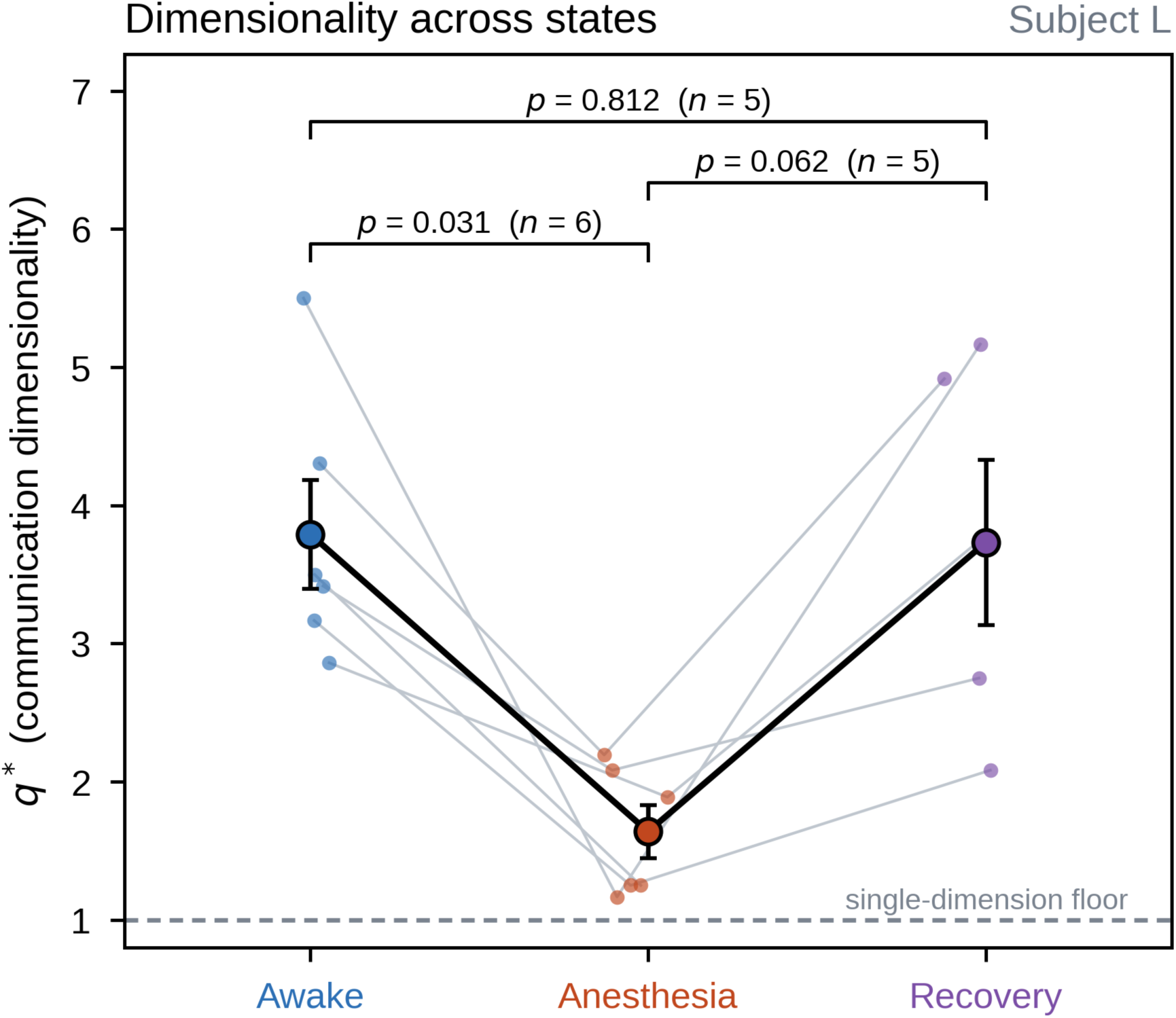
Anesthesia-induced communication dimensionality collapse is consistent in a distinct dataset in a third subject (related to Fig. 2). Communication dimensionality (*q\**) before, during, and after propofol anesthesia. Data obtained from a distinct dataset from main results, with a third subject (L), laminar recordings, and different sensory paradigm (passive auditory “oddball” paradigm; see Methods). Small dots: single sessions; large dots: median across sessions (*n*=6 sessions for Awake/Anesthesia, *n*=5 for Recovery). As in the main dataset (Fig. 2B), cortical communication collapsed to roughly a single dimension during anesthesia (median *q\** = 3.46 awake vs. 1.57 anesthesia, *p* = 0.031) and reversed on recovery (median *q* =* 3.75 recovery; *p* = 0.81 vs. awake). Note that the *p* value for recovery vs anesthesia (*p* = 0.062) was at its minimum achievable value of the signed-rank test for *n* = 5 sessions, and the dimensionality increase during recovery was consistent across all 5 sessions.

**Figure S3.**
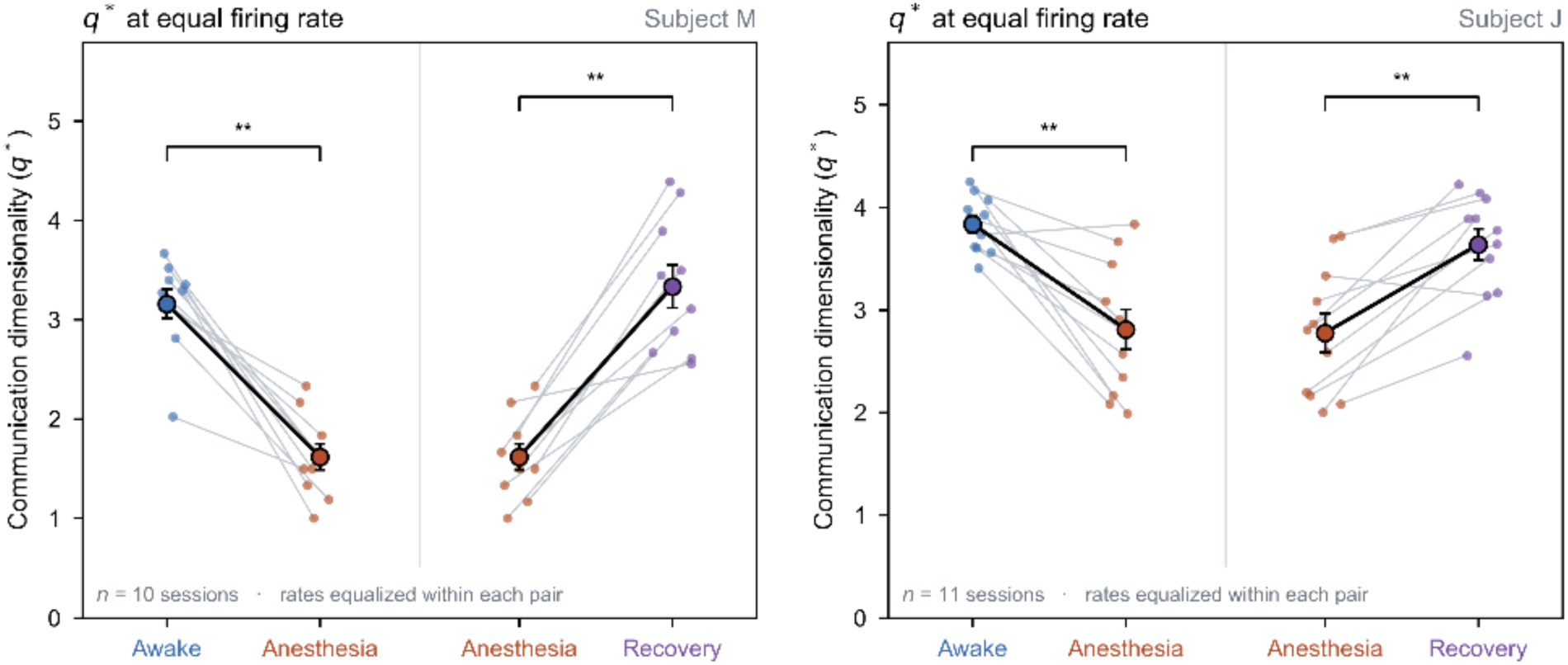
Communication dimensionality at matched firing rates (related to Fig. 2). Across-session mean ± SEM (dots: sessions) of communication dimensionality (q*) after spikes were randomly deleted so that each neuron had the same mean spike count in the two states compared. Specifically, spikes in the awake state (left side of each plot) or the recovery state (right side of each plot) were removed from each neuron to match the lower counts observed during anesthesia. Spike rates in the awake state were reduced to 6.6% (subject M) and 14.8% (subject J) of their original values; spike rates in the recovery state were reduced to 9.2% (subject M) and 20.1% (subject J). Communication dimensionality remained lower during anesthesia than in either waking state (Wilcoxon signed-rank test across sessions; ** p < .01, *** p < .001).

**Figure S4.**
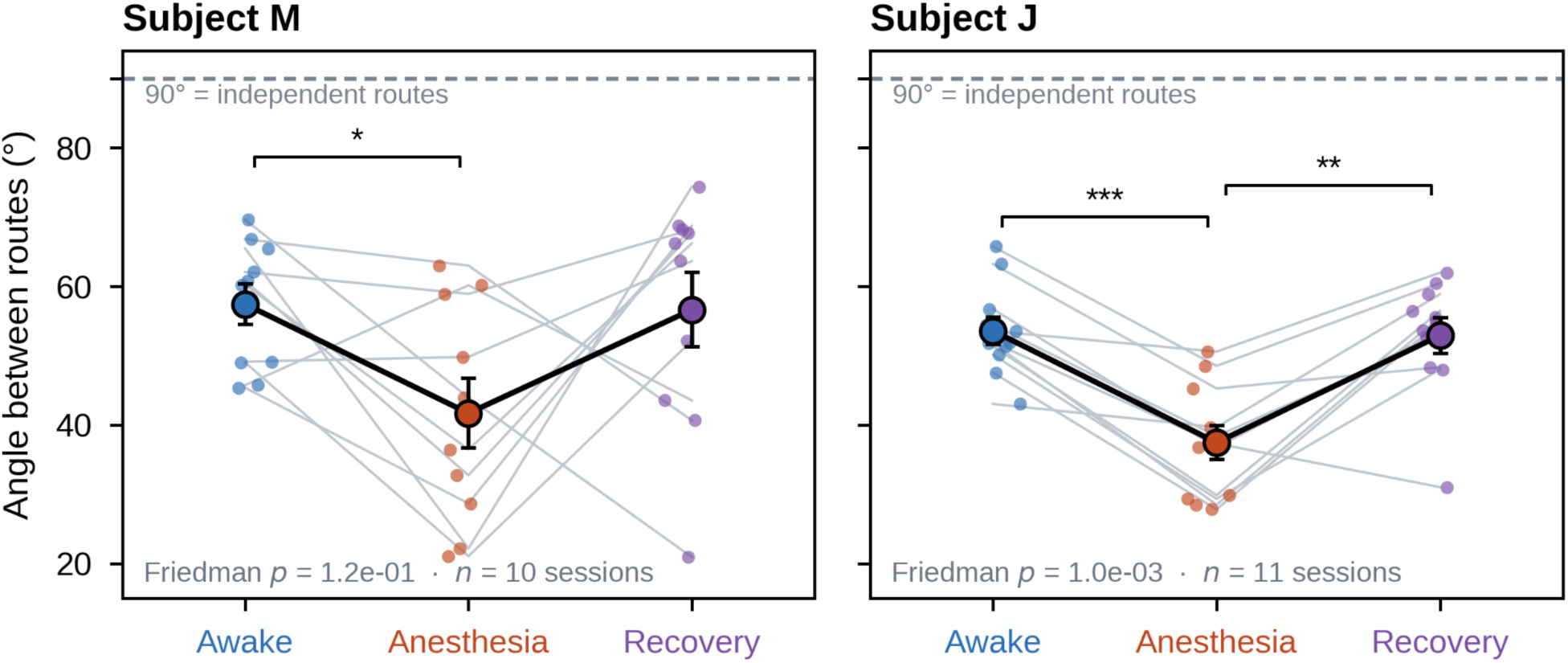
Angles corresponding to multiplexed communication routes (related to Fig. 4). For each cortical area, we took the rank-1 communication axis it maintains with each of its partners and computed the absolute angles between all pairs of those axes (range: 0° = a single shared broadcast dimension to 90° = fully independent routes). Angles were then averaged over areas and axis-pairs, and over the efferent (a source area’s axes to all of its targets) and afferent (a target area’s axes from all of its sources) directions. Each small dot is the resulting mean for one session; large symbols show mean ± SEM across sessions. Dashed line: 90° (fully independent routes). The mean angle fell from 57.4° awake to 41.7° anesthetized in subject M (*p* = 0.020) and from 53.6° to 37.4° in subject J (*p* ≤ 0.001). On recovery, angles returned to the awake range in both subjects (56.6° and 52.9°, both statistically indistinguishable from the pre-anesthesia awake state: *p* = 0.49 and *p* = 0.97). These results provide converging evidence, along with the “multiplexing index” results (Fig. 4), that under anesthesia an area’s routes to/from its different communication partners collapsed toward a single common direction.

**Figure S5.**
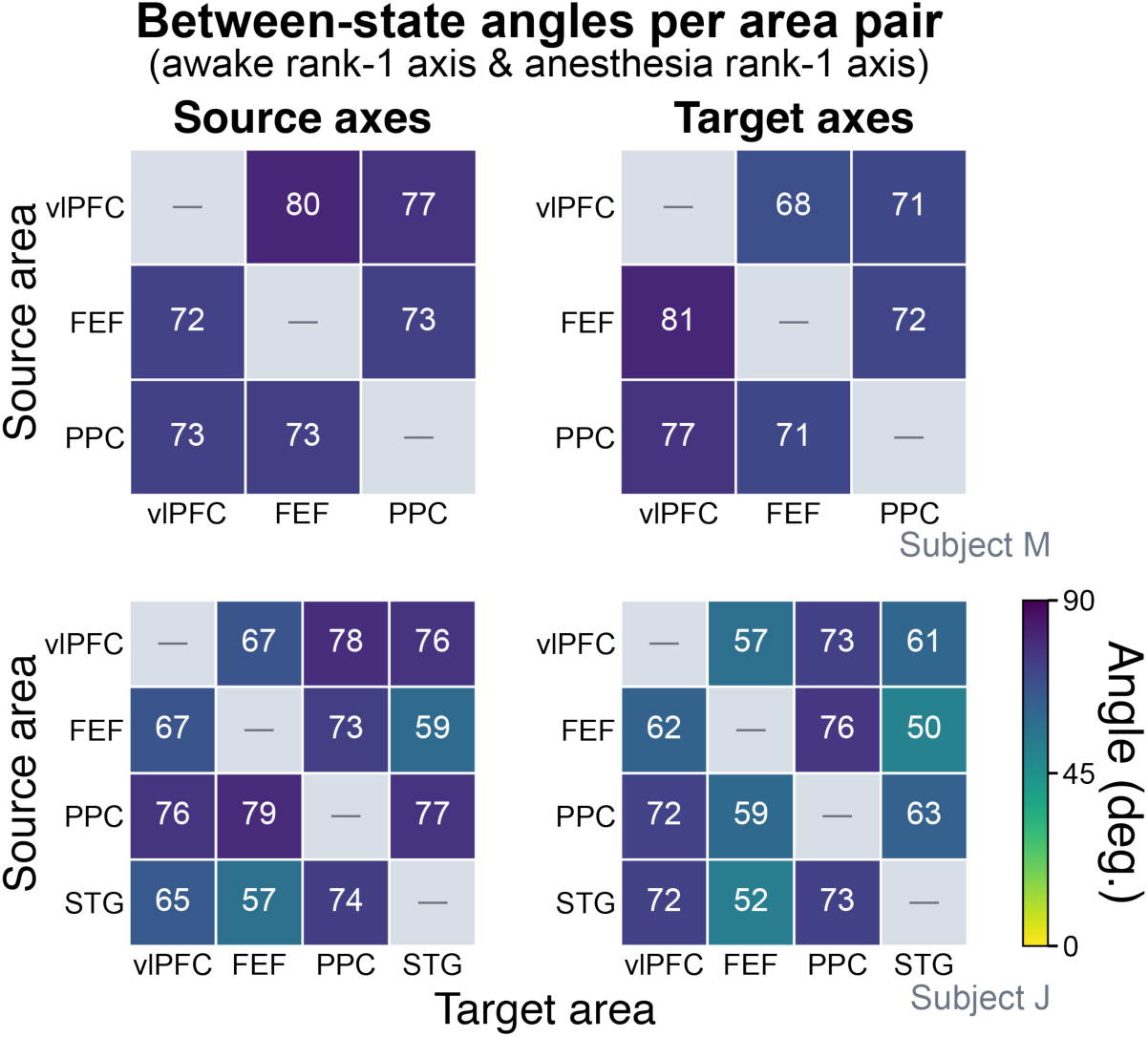
The communication subspace reorientation under anesthesia is consistent across area pairs. Related to Figure 5. Mean angles between rank-1 communication axes estimated during awake and anesthesia states, separately for each source (heatmap rows) and target (heatmap columns) area. Angles are broadly consistent across all area pairs.

**Figure S6.**
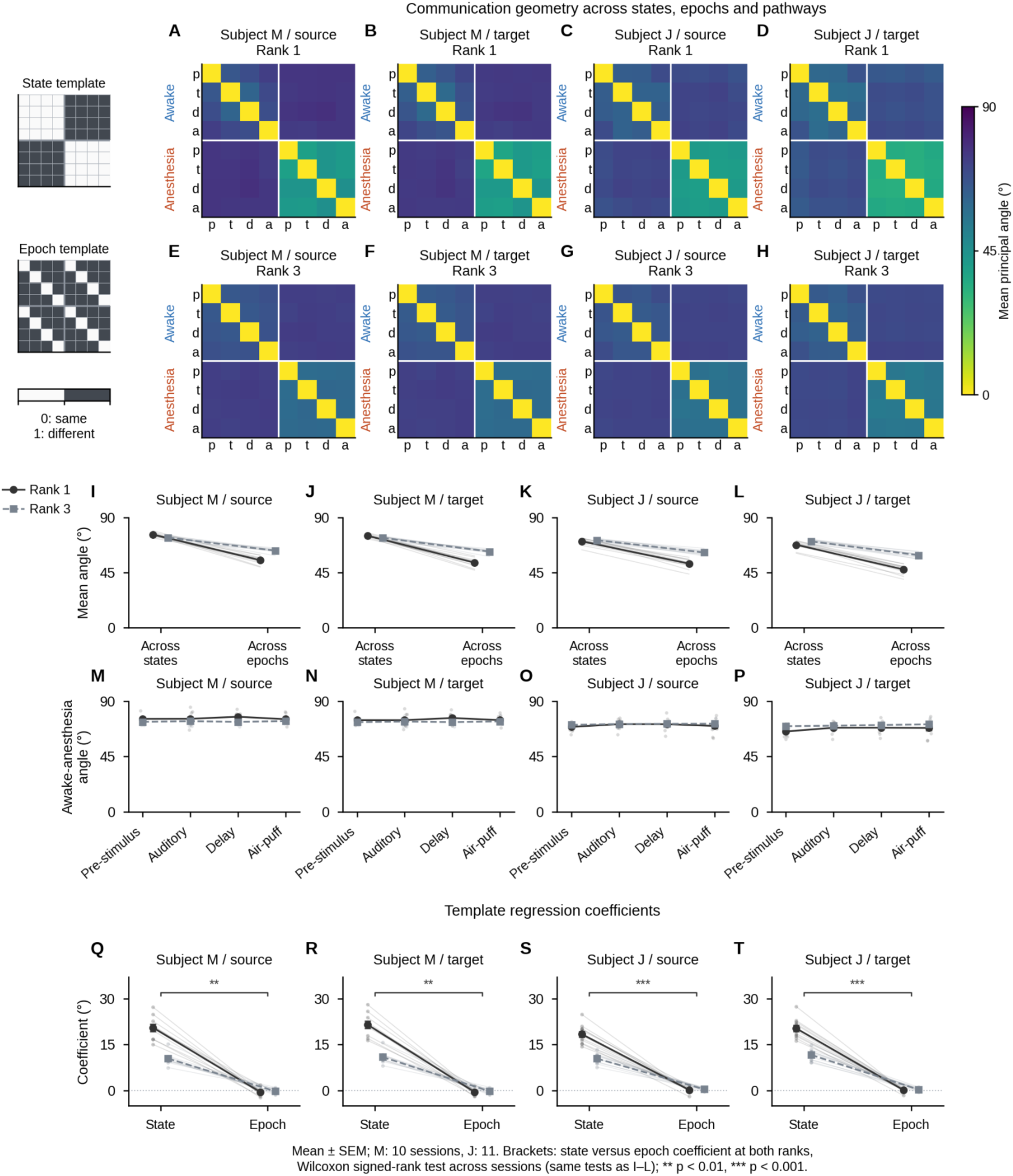
Communication geometry across anesthesia states, sensory paradigm epochs, and area pairs. Related to Figure 5. (**A**–**D**) Mean representational dissimilarity matrices (RDMs) showing the angles between rank-1 source (**A**,**C**) and target (**B**,**D**) communication axes between all 8 combinations of anesthesia state (awake, anesthesia) and sensory paradigm epoch (p: pre-stimulus; t: auditory tone; d: delay; a: tactile air-puff). Plotted RDMs are the means across all area pairs and sessions. Values range from 0° (no difference in communication axes between state/epoch conditions) to 90° (orthogonal axes between conditions); self-comparison diagonals are 0° by definition. (**E**–**H**) Corresponding mean RDMs for the mean of the 3 principal angles between rank-3 source (**E**,**G**) and target (**F**,**H**) communication subspaces. Left insets show binary regression templates: white, same state or epoch (0); dark gray, different (1). (**I**–**L**) Mean angles between communication subspaces either across states within an epoch (left within each plot) or across epochs within a state (right within each plot). Angles are plotted for both rank-1 communication axes (solid lines) and rank-3 communication subspaces (dashed lines). Faint lines show individual sessions. Communication subspaces are more dissimilar between anesthesia states than between sensory epochs (all *p* ≤ 0.002, paired two-sided exact Wilcoxon signed-rank test across sessions). (**M**–**P**) Mean angles between awake and anesthesia state source (**M**,**O**) and target (**N**,**P**) subspaces, computed within each sensory epoch. Angles are plotted for both rank-1 communication axes (solid lines) and rank-3 communication subspaces (dashed lines). Faint lines show individual sessions. Dissimilarity between awake and anesthesia states is consistent across sensory epochs. **(Q–T)** Coefficients of a regression of each session’s RDM on the two binary templates shown in the left insets, for source (Q, S) and target (R,T) subspaces. Each coefficient is the extra angle, in degrees, attributable to one factor with the other held fixed: the state coefficient is the difference between pairs differing in both factors and pairs differing in epoch alone, and the epoch coefficient the difference between pairs differing in both and pairs differing in state alone. Coefficients are plotted for both rank-1 communication axes (solid lines) and rank-3 communication subspaces (dashed lines). The state coefficient exceeded the epoch coefficient in every session (10 of 10 for subject M, 11 of 11 for subject J; ** p = 0.002, *** p = 0.001, paired two-sided exact Wilcoxon signed-rank test across sessions, uncorrected, each subject separately, the same tests as I–L).

**Figure S7:**
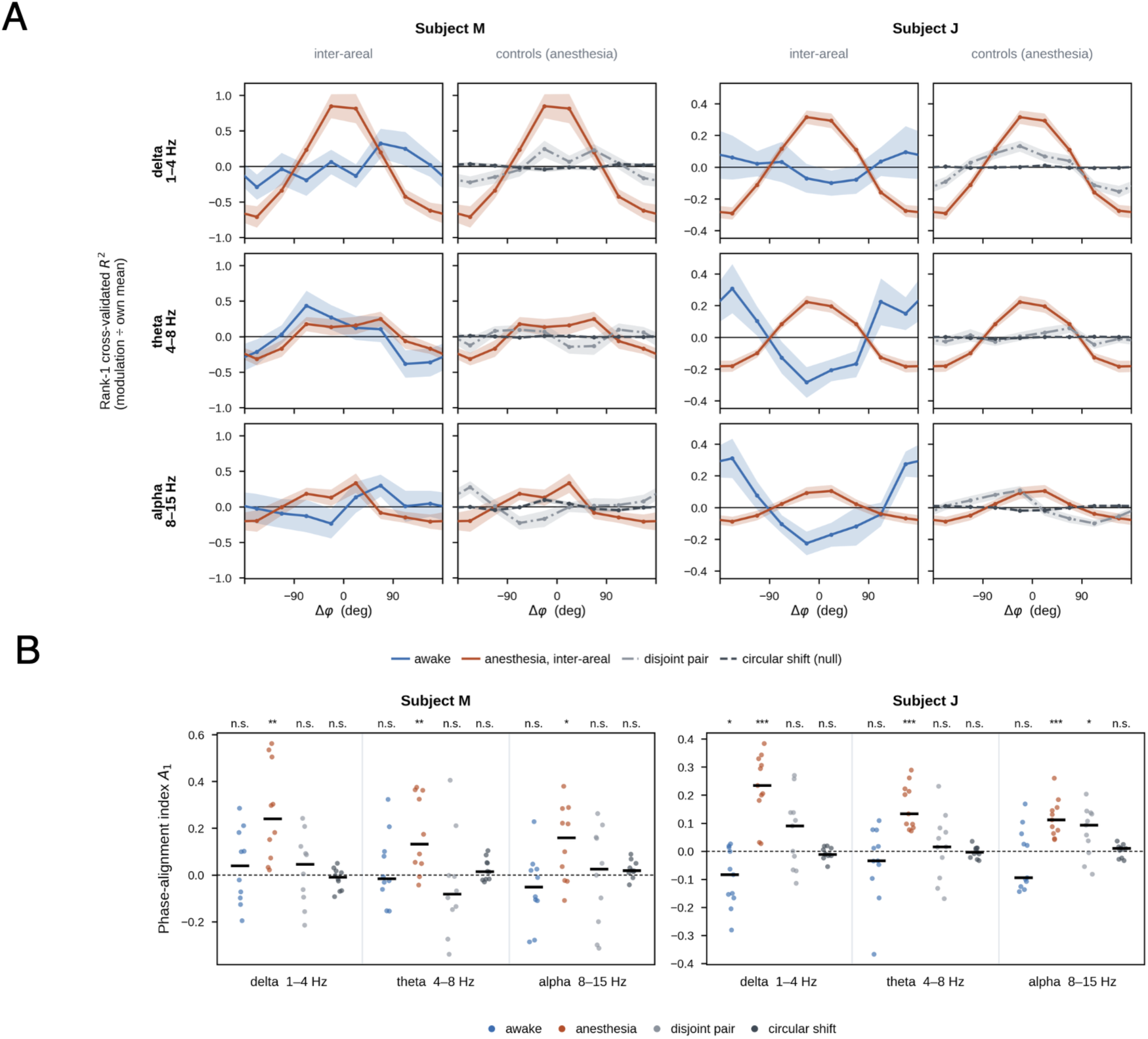
Relative phase gating of interareal communication appears in delta, theta and alpha under anesthesia (related to Fig. 6) (**A**) Rank-1 communication strength (cross-validated *R*^2^, expressed as the difference from its across-phase mean) as a function of the source-target LFP phase difference, for delta (1–4 Hz), theta (4–8 Hz) and alpha (8–15 Hz). Blue: awake state; red: anesthesia; black: circular-shift control; gray: disjoint-pair control (where relative phase and communication strength were estimated on distinct, non-overlapping area pairs). (**B**) Phase-alignment index for delta, theta, and alpha bands. Theta and alpha bands also exhibited significant modulation of interareal communication strength, but this modulation was generally weaker than observed for the delta band.

